# A Population-Threshold Mechanism for Probabilistic Action Initiation

**DOI:** 10.64898/2026.12.11.773288

**Authors:** Liangyu Tao, Vikas Bhandawat

## Abstract

Many natural behaviors are composed of discrete actions whose occurrence and timing are inherently probabilistic, yet the neural mechanisms that govern action initiation remain poorly understood. Using an identified neural population that rapidly elicits multiple aggressive actions in *Drosophila*, we investigated how neuronal activity is transformed into the probability of action initiation. Individual neurons exhibit homogeneous, adapting spiking activity and function collectively rather than as specialized modules. Stochastic activation experiments reveal a sharp population threshold: behavioral initiation requires coordinated recruitment of multiple neurons within a hemisphere. Behavioral probability, variability, and latency distributions are explained by a distributed rise-to-threshold mechanism in which a downstream decoder detects whether multiple neurons independently exceed a spike threshold within a critical time window. The population receives visual, auditory, and mechanosensory inputs and produces directionally biased behavioral outputs. Together, these findings identify a quorum-like population-threshold mechanism that converts sensory inputs into directed, probabilistic actions.

## Introduction

A central goal of systems neuroscience is to understand how neural circuits generate behavior. While some behaviors can be described as deterministic sensorimotor transformations^1–4^, many natural behaviors are better viewed as a series of probabilistic action-selection events.

Aggressive interactions, courtship displays, exploratory behaviors, and feeding, among other behaviors, are composed of multiple discrete actions whose occurrence, timing, and ordering vary substantially even under similar external conditions. Although much progress has been made in identifying neurons that promote or suppress specific behaviors^5–18^, the circuit mechanisms that determine whether and when a given action will occur on a particular trial remain poorly understood.

A prominent framework for understanding probabilistic behavior is the rise-to-threshold model, in which neural activity evolves toward a decision boundary and an action is initiated when that boundary is crossed^19–21^. Variants of this framework have successfully explained behavioral variability in perceptual^22–25^, cognitive^26^, and motor tasks^27–31^ by linking the probability and timing of behavior to fluctuations in neural activity. In these models, behavioral probability emerges from the interaction between deterministic neural signals and stochastic fluctuations, such that neural activity specifies the likelihood of an action while noise determines whether and when that action occurs on an individual trial. Most neural implementations of threshold-based decision making invoke one of a small set of computational mechanisms. Actions may be triggered when the activity of individual neurons reaches a critical firing rate^32^, when accumulated sensory evidence exceeds a decision bound^33,34^, or when neural population dynamics transition into a stable attractor state^35^ associated with behavioral commitment.

Despite the success of these frameworks, it remains unclear how threshold computations are implemented in neural circuits that control natural behavior. In particular, many natural behaviors are not isolated decisions but are instead composed of multiple discrete actions whose probabilities change over time and depend on both sensory context and behavioral history.

During courtship, aggression, exploration, and feeding, animals repeatedly transition among alternative actions, generating behavioral sequences that are predictable at the population level yet stochastic in individual instances. Moreover, the relationship between neural activity and behavior is often plastic. The same sensory stimulus or neural activation can produce different behavioral outcomes depending on recent experience, internal state, or ongoing behavior. Such plasticity implies that the computations linking neural activity to action probability can change over time. Although threshold models provide a useful description of how individual actions may be selected, much less is known about how identified neural populations generate action probabilities, how these probabilities are dynamically regulated, and how they ultimately give rise to complex behavioral sequences.

Aggressive interactions in *Drosophila* provide an attractive system for addressing this question. Aggression is composed of multiple discrete actions, including wing threats, thrusts, and lunges, whose occurrence and timing vary substantially across encounters^36,37^. Recent work identified the CL062 neurons as a small population capable of rapidly eliciting aggressive actions ^36,38^ when activated optogenetically. Unlike circuits proposed to regulate persistent aggressive states ^6,16,39–44^ that alter the overall likelihood of aggression over extended timescales, activation of CL062 neurons promotes immediate behavioral responses that remain probabilistic from trial to trial. Thus, CL062 neurons occupy a potentially important position in the sensorimotor transformation underlying aggressive behavior: they are sufficiently downstream to directly influence action initiation, yet behavioral output remains variable despite controlled activation. These features make the CL062 population a uniquely tractable system for investigating how the activity of an identified neural population is converted into the probability of executing a behavioral action. Because there has been no physiological characterization of the CL062 neurons, the relationship between activity within the CL062 neurons and behavior is not known.

Here, we combine targeted optogenetic stimulation, whole-cell electrophysiology, behavioral analysis, and connectomic analysis to determine how CL062 activity is translated into behavior. We find that CL062 neurons do not appear to individually specify distinct aggressive actions.

Instead, behavioral output emerges from the collective activity of the population and is best explained by a population-level threshold mechanism in which multiple neurons must be recruited before movement is initiated. This framework quantitatively accounts for both the probability and timing of behavioral responses and suggests that stochastic action initiation arises from coordinated activity across a neural population rather than from the activity of any single neuron. More broadly, our results provide a mechanistic link between neural population activity and behavioral probability, illustrating how a small circuit can transform graded neural activation into reliable yet inherently stochastic behavioral decisions.

## Results

### CL062 neurons respond uniformly to optogenetic stimulation whose activity is linked to action initiation

Analysis of publicly available electron microscopy data^45,46^ shows that the CL062 population contains 8 morphologically similar neurons per hemisphere. A split-Gal4 line that labels CL062 (**Fig. 1a**), referred to here as CL062-split, also labels an additional neural population that does not affect aggressive actions. The CL062-split labels between 5-7 neurons in each hemisphere (**Fig. 1a**). We recorded from the CL062 neurons in a head-fixed preparation while assessing aggressive actions (**Fig 1b, Svideo1**). Behavior was monitored using three cameras: two monitoring the wings and one tracking locomotion with FicTrac; however, locomotion is not analyzed here, and the trackball serves only as a substrate. DeepLabCut was used to track body and wing features. A digital mirror device (DMD) enables optogenetic activation of different subpopulations of CL062 neurons^38,47,48^ that express the red-shifted channelrhodopsin, CsChrimson^49^. The CsChrimson also carries a constitutively active fluorescent marker, which was used to target the recording electrode to the CL062 neurons. A single trial is shown in **Fig. 1C**. In this trial, the DMD is used to do full-field stimulation (red oval in **Fig. 1c**). The CL062 neurons are spiking neurons; although the size of the spikes is small – perhaps due to the distance from a putative spike initiation zone (**Fig. 1-S2**)– as in many invertebrate neurons^50^, the spikes could be automatically detected (**Fig. 1-S1**). In many trials, the fly extended its wings, quantified by wingspan, the distance between the markers on the two wings (**Fig. 1c**, bottom panel). Wing extension showed a short-latency increase after membrane potential changes, though its time course did not mirror spiking or membrane potential (**Fig. 1c**), nor did behavior feed back onto neural activity. Although CL062 activity reliably precedes wing extension, single CL062 neurons do not dictate their moment-to-moment dynamics. The CL062 neurons’ response to optogenetic stimulation is uniform (**Fig. 1d**). One measure of uniformity is the similarity of the time course of membrane potential changes across different cells. The voltage response of CL062 neurons to optogenetic stimulation is well described as that of a resistance-capacitance (RC) circuit driven by a current input through the opening of light-gated Chrimson channels. Individual trials are well fit by the parameters derived from the average (**Fig. 1d, top left**). Except for a few outliers, all trials across cells exhibit a similar time constant (**Fig. 1d, top right**), implying that the cells are homogeneous in their response to optogenetic stimulation and that the variance in time constant between cells is comparable to the trial-to-trial variance (**Fig. 1d, bottom right**). Moreover, ongoing behavior has little effect on whether the membrane potential can be described as an RC circuit. The trials with a behavioral response appear to have significantly slower response kinetics, although the difference is small (**Fig. 1d, bottom left**).

**Figure 1.**
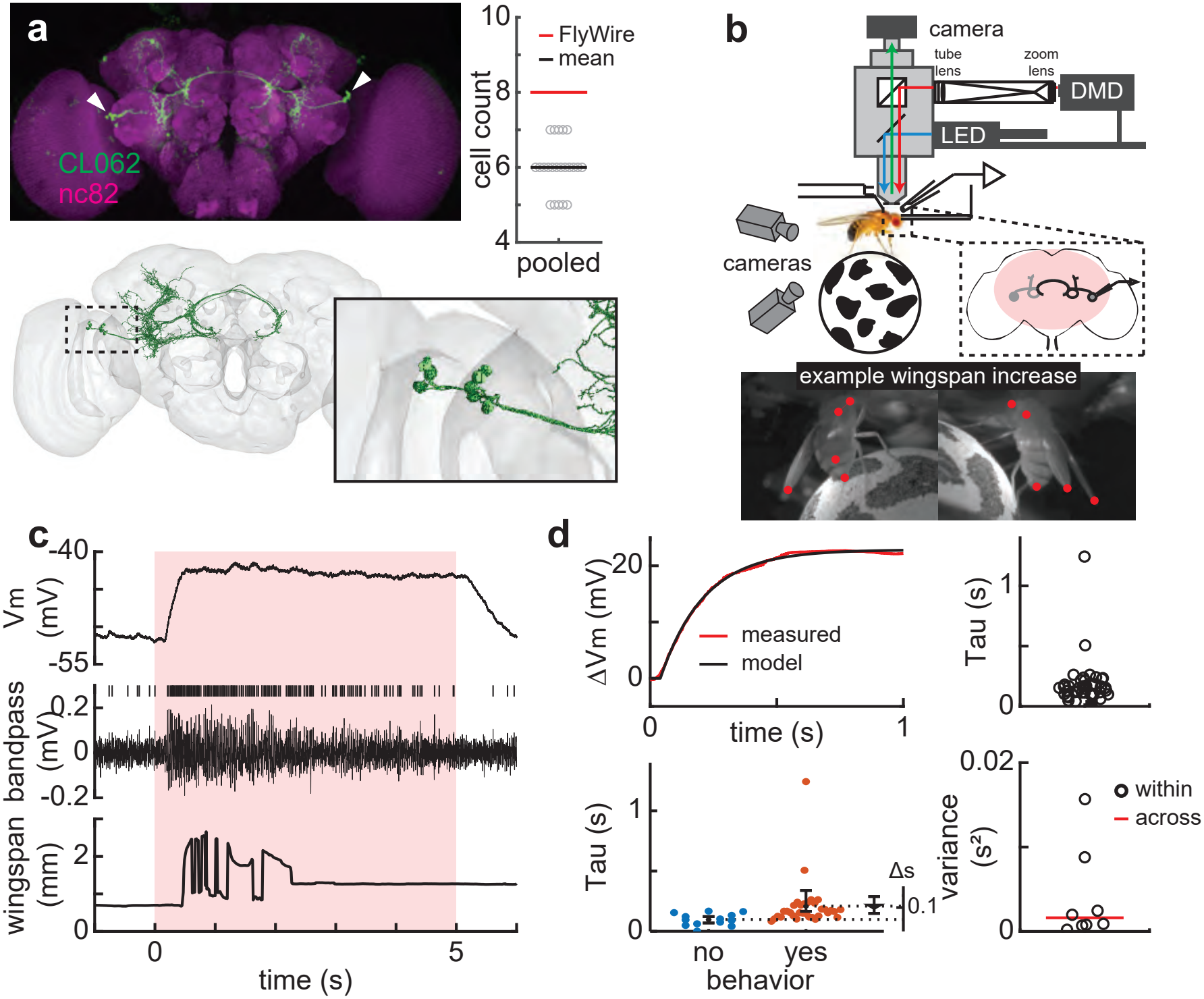
CL062 neurons respond uniformly to optogenetic stimulation and initiates action. **a.** *Top left*: CL062 neurons labeled using the CL062 Split-Gal4 line (GMR22D03-AD ∩ GMR20E08-DBD > CsChrimson.mVenus) in female flies; White arrows mark cell bodies. *Top right:* number of CL062 neurons labeled per hemisphere. Black line: mean across hemispheres; red line CL062 counts in FlyWire (left = 8, right = 9). *Bottom:* FlyWire reconstruction of CL062 neurons; boxed region is enlarged on the right. **b.** *Top*: schematic of the recording setup. A digital micromirror device (DMD) delivered spatially restricted optogenetic stimulation (617 nm, 1 mW/cm²; pink region) while neural activity was recorded using whole-cell patch clamp. *Bottom:* example video frame showing optogenetically evoked wing extension; tracked head, thorax, abdomen, and wing tips are shown in red. **c.** Example trial from a CL062 neuron showing (top to bottom): raw membrane voltage (V_m_), bandpass-filtered voltage (30–300 Hz) with detected spikes, and wingspan. **d.** Optogenetically evoked membrane voltage were modeled as an RC circuit. *Top left:* example RC fit to the stimulus onset period from a single trial. *Top right:* fitted time constants across all trials at this duration and intensity (n = 46 trials from 8 cells). *Bottom left:* trials with wingspan increases show about 0.1s increase in time constant (33 behavior vs. 13 no-behavior). *Bottom right:* variance in time constants across flies is comparable to variance within flies (one-way ANOVA; F = 1.482, p = 0.203; One outlier trial with time constant of 1.3 s was excluded).

In sum, CL062 neurons are a small, uniform population whose activation triggers wing extension, but whose individual members do not determine the behavior’s fine-scale dynamics.

### Action initiation requires sustained CL062 spiking, after which spike rate predicts behavioral probability

Activation of CL062 neurons resulted in aggressive behavior with a short latency. However, multiple lines of evidence suggest that single CL062 neurons do not drive moment-by-moment actions. First, in trials in which there was behavior, the behavioral latency, the time course of the behavioral response, and its eventual termination were variable (**Fig. 2a**); this variability stands in sharp contrast to the stereotypical voltage and spike responses. Second, many trials exhibited robust spiking without any behavioral response (**Fig. 2-S1**), indicating that CL062 activity increases the probability of behavior rather than deterministically specifying its occurrence.

**Figure 2.**
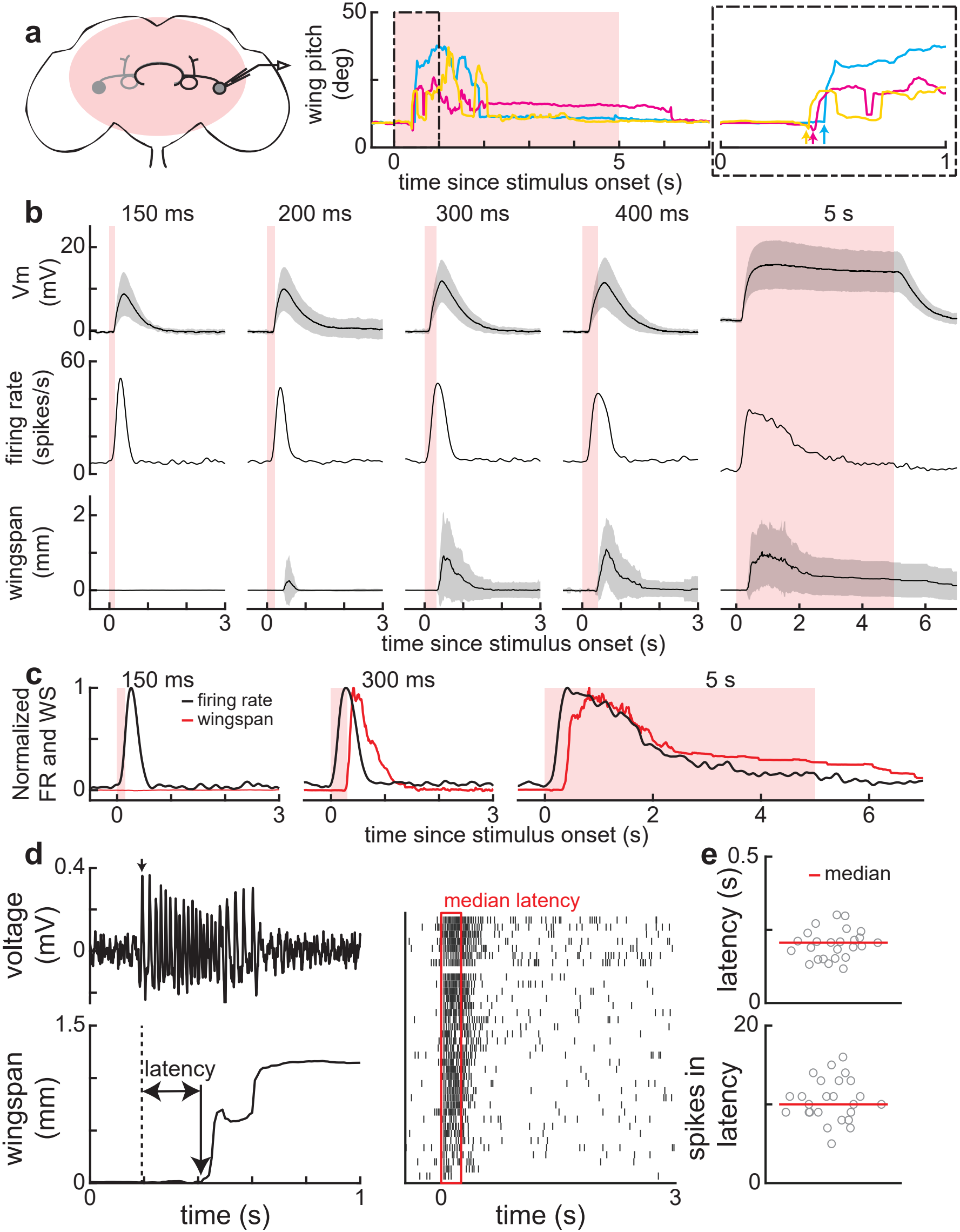
Sustained CL062 spiking is required to initiate behavior, after which firing rate predicts behavioral strength. **a.** Right wing pitch from three example trials from optogenetic stimulation (red shaded region; 617 nm, 1 mW/cm²). The first second of each trace (boxed) shows that movement onset (arrows) occurs within ∼400 ms of stimulus onset but is variable across trials as are behavioral dynamics. **b.** Population averages (mean ± SD) showing baseline-subtracted membrane voltage (V_m_), firing rate (FR), and wingspan for stimulus durations of 150 ms (n = 22 Vm trials, 18 FR/WS trials; 4 cells), 200 ms (n = 40, 36; 7), 300 ms (n = 41, 37; 7), 400 ms (n = 41, 34; 7), and 5 s (n = 53, 45; 9). Stimuli ≥200 ms can drive wing behavior. Sustained wingspan elevation is correlated with sustained firing rate for the 5 second stimulation. **c.** Normalized mean firing rate and wingspan from (**b**) for 150 ms, 300 ms, and 5 s stimulation. Wingspan tracks firing rate dynamics; 150 ms fails to evoke behavior. **d.** Left, example 300 ms trial illustrating latency from the first stimulus-driven spike to movement onset. **Top right**: distribution of spike-to-movement latency across all 300 ms trials. Here 0 is the first stimulus-induced spike. **Right:** Trials aligned to stimulus onset; the median latency period is boxed. **e. Top:** Distribution of latency from first spike to behavior onset. **Bottom:** Distribution of spike counts from first spike to behavior onset.

Although individual trials exhibit considerable variability, CL062 activity is strongly related to behavior. There is a clear relationship between the average firing rate and behavioral probability, which is reflected in the average wingspan, across the different stimulus conditions once the stimulus duration is increased beyond 200 ms (**Fig. 2-S1**). A brief stimulus of 150 ms is insufficient to elicit a behavioral response (**Fig. 2b, c**), whereas extending the stimulus beyond 200 ms substantially increased the likelihood of a response. At an even longer duration of 300 ms, as many trials elicit a behavioral response as do longer-duration stimulation. Thus, sustained spiking is necessary for behavior (**Fig. 2c**). Once behavior occurred, the average magnitude of the response covaried with average spike rate. As stimulus duration increased, both spike rate and wingspan adapted, and the average behavioral response closely tracked the average firing rate (**Fig. 2c and Fig. 2-S1**).

The relationship between spiking and behavior is consistent with the idea that CL062 neurons must fire multiple spikes before the onset of behavior. To estimate the average number of spikes required to elicit behavior, we identified the first stimulus-evoked spike and the time between the spike and behavioral onset for each 300 ms trial; we focus on 300 ms duration because this is the shortest duration that reliably drives behavior in almost all flies (**Fig. 2d**). The median latency was 206 milliseconds (**Fig. 2e top**). Next, we estimated the distribution of spike numbers before the median time-to-behavior. The number of spikes ranged from 5 to 16, with a median of 10 (**Fig. 2e bottom**).

### At least four CL062 neurons in a single hemisphere are necessary for behavior

Thus far, we have recorded from a single CL062 neuron while stimulating all the CL062 neurons labeled by CL062-split. These experiments suggest that the CL062 neuron’s average firing rate correlates strongly with average behavioral output, but not with moment-by-moment behavior. These observations raise the question of what neuronal activity variable reaches the threshold for behavior initiation. There are two broad possibilities: First, behavior might reflect the combined action of many or all CL062 neurons; since their electrophysiological responses to optogenetic stimulation are similar, the average spike rate of the combined population will closely resemble that of any single neuron. Second, it is possible that one/subset of neurons drives much of the wing extension behavior and that different CL062 subsets drive different behaviors. Consistent with the second possibility, different CL062 neurons connect to different downstream neurons^38^. To investigate the relationship between the number of neurons activated and behavior, we used SPARC (Sparse Predictive Activity through Recombinase Competition) to activate different numbers of CL062 neurons^51^ in the head-fixed preparation. When there are five neurons in all, no change in wingspan is observed (**Fig. 3a, top row**); when there are six neurons, we do observe a behavioral response (**Fig. 3a, bottom row**). In all, we performed experiments on 24 flies, of which 13 had four or fewer CL062 neurons; none of these flies showed any behavioral response (**Fig. 3b**). In flies with five or more cells, the probability of observing behavior increased. However, even flies with ≥ 5 neurons did not consistently exhibit a behavioral response, in stark contrast to flies with the full complement of ∼12 neurons (**Fig. 3b**). These results suggest that at least five neurons are necessary for behavioral responses, and that the probability of behavioral responses increase with the number of activated neurons.

**Figure 3.**
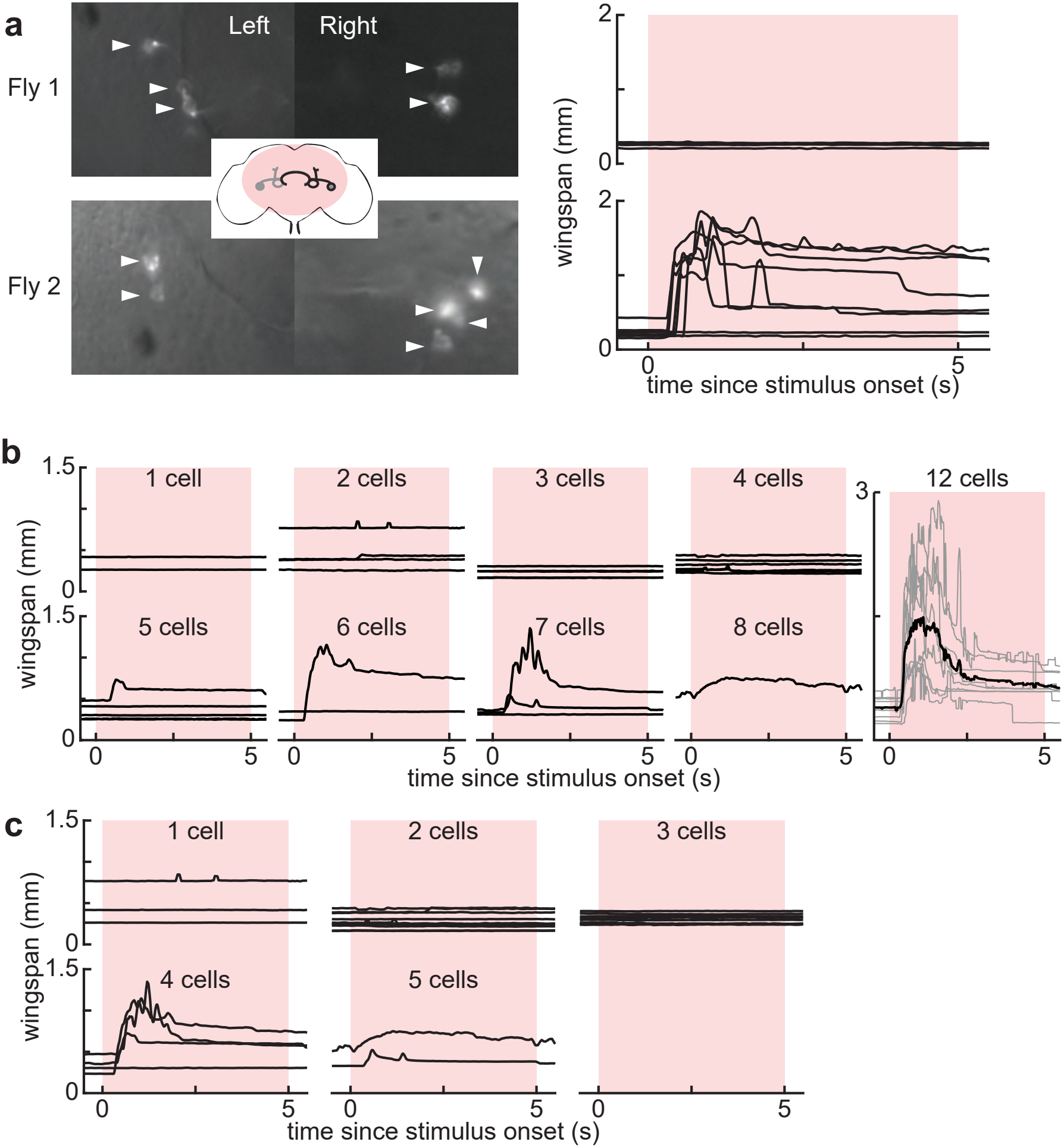
A minimum of 4 CL062 neurons in a single hemisphere are required for wing movement. **a.** *Left:* Epifluorescence images of CL062 neurons stochastically expressing CsChrimson (CL062-split > SPARC2-D-CsChrimson-tdTomato) in two example flies. White arrows indicate labeled cell bodies. *Right:* wingspan responses during optogenetic stimulation (red shaded region) for the same flies. Stimulation induces an increase in wingspan in fly 2 but not fly 1. Each black trace represents a single trial (n = 4 and 8 trials, respectively). **b.** Wingspan responses as a function of the total number of activated CL062 neurons (sum of left and right hemispheres). Changes in wingspan are observed when ≥5 neurons are activated. Each black line represents the mean response of a single fly (n = 4–8 trials per fly). *Right:* wingspan responses following non-stochastic CsChrimson activation of all CL062 neurons in patch-clamp flies. Each gray line represents the mean of a single fly (n = 8 flies, 2–10 trials per fly); the black line indicates the across-fly mean. **c.** Same as B but the wingspan responses as a function of the *maximum* number of activated CL062 neurons per hemisphere. Changes in wingspan are observed when ≥4 neurons in a single hemisphere are activated.

Although CL062 neurons are bilateral, there are differences in their connections to downstream neurons based on whether these neurons are ipsilateral or contralateral. Therefore, we analyzed whether the number of neurons on each side of the brain made a difference. We found that, except for one fly, we observed behavior whenever one side of the brain had at least 4 neurons (5/6 flies, **Figure 3c**). All flies with ≥ 3 neurons on one side are shown in **Fig 3-S1**; no flies with 3 neurons show a response, except for one fly, all flies with 4 or more neurons show responses.

Since only the wing behavior can be quantified in the head-fixed preparation, to investigate whether other behaviors have similar dependency, we repeated the same experiment in a freely behaving fly using a modified version of our previously described chamber ^38^ with four views of the fly instead of two for improved tracking (**Fig. 4a**). We once again employed SPARC to activate different numbers of neurons. Once again, we found that the flies neither performed thrust nor wing threats when only <4 neurons were present on one side of the brain (**Fig. 4b**). As in the case of head-fixed flies, we found that when at least 4 neurons are present on one side of the brain, there is a behavioral response (**Fig. 4b**). All flies with four or more neurons in one hemisphere perform thrusts and wing extensions. Although the strength of thrust or wing expansion varied between flies, if a fly performed thrust, it also showed wing threat.

**Figure 4.**
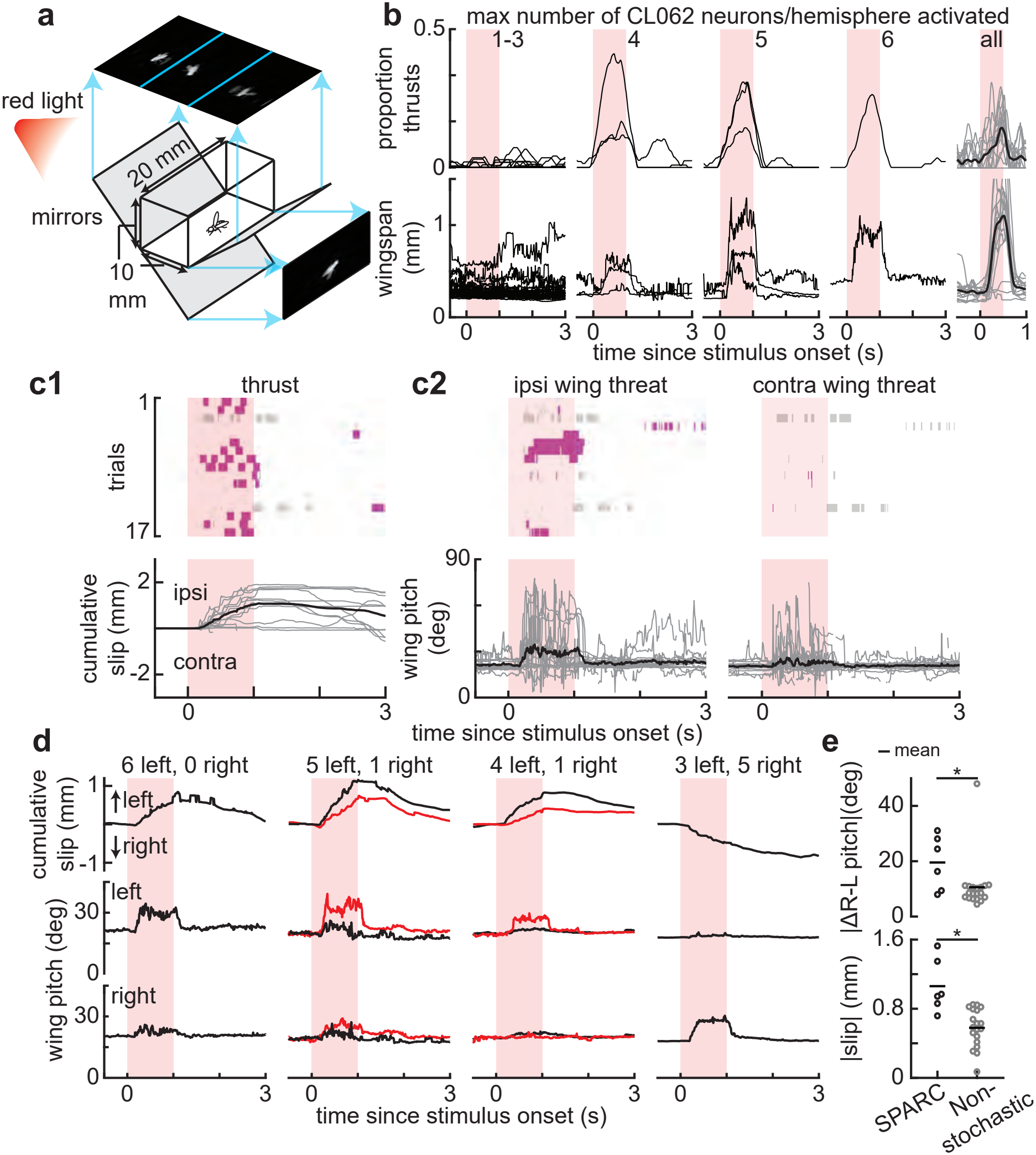
CL062 neurons drive directional thrusts and wing threats. **a.** Schematic of the behavioral assay. A single fly was placed in a rectangular arena surrounded by three mirrors, allowing two cameras to capture 4 views of the fly. Optogenetic stimulation was delivered using a red LED (617 nm, 1 mW/cm², 1 s). **b.** Left, stochastic CsChrimson expression in CL062 neurons (GMR22D03-AD ∩ GMR20E08-DBD > SPARC2-D-CsChrimson-tdTomato). Thrusting and increases in wingspan are observed when ≥4 neurons in a single hemisphere are activated.Black lines show per-fly means (6–19 trials per fly). Right, thrust and wingspan responses during non-stochastic activation of all CL062 neurons (617 nm, 1 mW/cm², 0.5 s). Gray line show per-fly mean (n = 15 flies, 5–32 trials per fly); the black line indicates the across-fly mean. **c.** Ethograms from a single fly with six neurons in the left hemisphere and no neurons on the right hemisphere **c1.** Top: Ethogram showing thrusts. Bottom: Thrust is towards the left side as shown by the sideways slip. **c2.** Ethograms show flies perform ipsilateral (left) but not contralateral (right) wing threats; gray shading indicates frames with low tracking confidence and are mostly stationary wings (see Methods). Although contralateral-only wing threats were not observed, occasional partial contralateral wing elevation and bilateral wing raises occurred. Gray lines indicate individual trials; the black line indicates the mean across trials. **d.** Mean cumulative slip and unilateral wing pitch for six flies exhibiting directional behavior. Flies are ordered by the difference in the number of activated CL062 neurons between hemispheres. Directional slip and wing elevation are biased toward the hemisphere with more activated neurons; directional movement is observed when ≥4 CL062 neurons are activated in a single hemisphere. **e.** SPARC flies with at least 4 neurons activated within a single hemisphere has a significantly increase in their wing pitch lateralization during threats (**Top**, p=0.04, two-sided permutation test) and larger sideways slip (**Bottom**, p< 0.001, two-sided permutation test).

Overall, using SPARC to vary the number of activated neurons revealed that behavior occurred only when a minimum number of CL062 neurons in a single hemisphere were activated. Different aggressive actions occurred together rather than independently.

### CL062 neurons predominantly affect behavior on the ipsilateral side

The preceding results suggest that action initiation depends on coordinated recruitment of multiple CL062 neurons. A key unanswered question is whether the population variable that governs threshold crossing contains information beyond action probability. In many rise-to-threshold models, reaching threshold determines whether and when an action occurs, while other neural signals specify the content of the ensuing behavior. Because sensory inputs to CL062 are strongly lateralized and individual CL062 populations are anatomically segregated between hemispheres, we asked whether the side of population recruitment influences the direction of the resulting action.

While performing the stochastic-labeling experiments using SPARC, we identified a fly in which all six labeled CL062 neurons were confined to the left hemisphere and none were labeled on the right. This configuration provided a natural experiment in which the action-initiation threshold could be crossed by activity in only one CL062 population. The fly exhibited robust thrusts and wing threats (**Fig. 4c1**, **Svideo2**), indicating that unilateral recruitment of the population was sufficient for behavioral initiation. However, these behaviors were strongly biased toward the ipsilateral side. Directional thrusting movements, quantified as sideways slip, occurred exclusively toward the left side (**Fig. 4c1**). Similarly, wing threats preferentially involved the left wing, as revealed by both the ethograms and the average wing-pitch changes (**Fig. 4c2**). Across six flies showing large asymmetries in CL062 recruitment, thrusting and wing movements were consistently biased toward the side containing the greater number of labeled neurons (**Fig. 4d, Fig. 4-S1**). The asymmetry in both wing movement and thrust are significant (**Fig. 4e**).

These observations suggest that the extent of CL062 recruitment determines the probability of crossing the behavioral threshold, whereas the side of recruitment determines the direction of the resulting action. Thus, the population activity of CL062 appears to encode both whether an action will occur and where it will be directed. This organization allows a distributed rise-to-threshold mechanism to preserve spatial information present in sensory inputs while simultaneously implementing probabilistic action initiation.

The SPARC experiments suggest that the effect of CL062 on behavior is lateralized, i.e., stronger on the ipsilateral side. However, it can also weakly affect behavior on the contralateral side. One mechanism that could explain this effect is that the CL062 neurons do cross the mid-line and might affect the CL062 neurons on the contralateral side. To test this idea, we used the head-fixed preparation to evaluate whether activating CL062 neurons on one side activates the CL062 neurons on the other side. We recorded from the CL062 neurons while either activating the CL062 neurons on both sides or each side individually (**Fig. 5a**). We found that activating the CL062 neurons ipsilaterally produced the same depolarization as activating them bilaterally, and that CL062 neurons on one side had only a small effect on the CL062 neurons on the other side. This result suggests that there is only a small interaction between CL062 neurons on the two sides of the brain (**Fig. 5b**) consistent with the observation that contralateral stimulation only evokes a small voltage response (**Fig. 5b**). Given that a spike rate of ∼50Hz in multiple CL062 neurons are important for a behavioral response, inter-hemispheric interaction between CL062 neurons is unlikely to produce that response.

**Figure 5.**
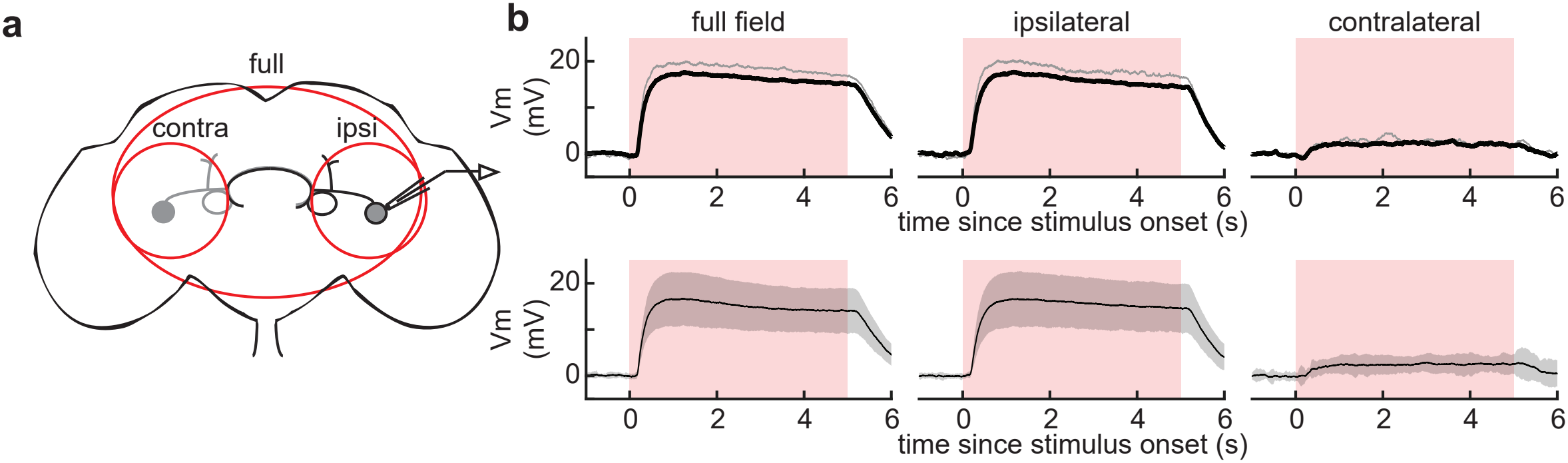
There are no cross hemisphere functional connections between CL062 neurons. **a.** Schematic showing regions targeted during ipsilateral and contralateral optogenetic stimulation (617 nm, 1 mW/cm²) relative to the recorded CL062 neuron. **b.** Baseline-subtracted CL062 membrane voltage**. Top:** Example recordings from a single fly showing responses to full-field, ipsilateral, and contralateral stimulation. Gray traces indicate a single trial; the black trace shows the trial average (n = 9, 8, 9 for full field, ipsilateral, and contralateral). **Bottom**: Population summary across flies (mean ± SD; 5 cells) for full-field (n = 33 trials), ipsilateral (n = 32 trials), and contralateral (n = 32 trials) stimulation conditions.

### The relationship between CL062 neuron firing and behavior exhibits short-term plasticity

Together, these results show that CL062 neurons act independently on the two sides of the brain and that their behavioral effects are strongest ipsilaterally, making them well-suited to mediate short-latency, well-directed responses. Having established the lateral organization and the absence of strong crosstalk between hemispheres, we next asked whether the relationship between CL062 activity and behavior evolves over time, an important feature of aggressive behaviors. Exposure to increased stimulus primes the animal to aggression. To test this idea, the CL062 neurons were driven with progressively stronger stimuli (**Fig. 6a**). The relationship between firing rate and behavior is sensitized or primed. The behavior occurs with shorter latency and requires fewer spikes (**Fig. 6b**). As light intensity increases, the spiking response remains similar but the behavior occurs at a lower firing rate and the relationship between firing rate and wingspan becomes steeper (**Fig. 6b**). This sensitization can be characterized by estimating the linear filter between firing rate and behavior which exhibits a faster and higher peak for later higher intensity stimuli (**Fig. 6c**).

**Figure 6.**
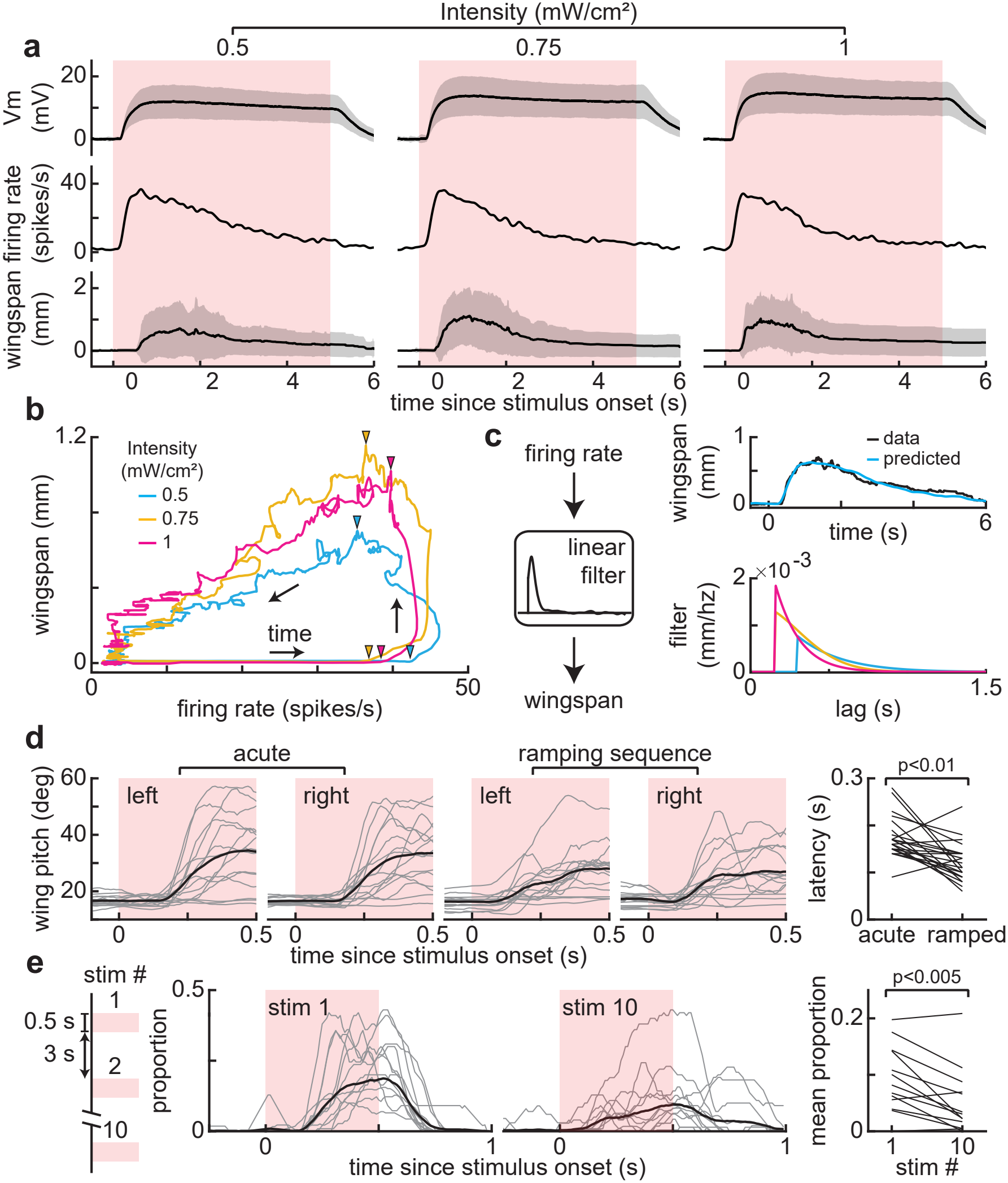
Wing movements scale with increasing stimuli and adapt with repeated stimuli. **a.** Population-averaged CL062 membrane potential, firing rate, and wingspan responses to optogenetic stimulation (red shaded region) delivered sequentially at three intensities with 5-s inter-block intervals (mean ± SD; n = 49–50 trials across 8 cells). **b.** Phase plots of mean firing rate versus mean wingspan for each intensity over the time course of a trial. Arrows indicade direction of time and triangles indicate when wingspan initially rises (t=380, 180, 170 ms) and when the wingspan peaks (t=1370, 960, 640 ms) for 0.5, 0.75, and 1 mW/cm² stimulus respectively. **c.** A linear filter predicting mean wingspan from mean firing rate at each intensity. Increasing stimulation intensity prodcues faster and larger wingspan responses, reflected by reduced filter latency and increased peak. **d. Left:** average left and right wing pitch in freely walking flies during optogenetic stimulation delivered either after a prolonged rest period (≥5 min since the previous stimulus; “acute”) or during a sequence of ramping stimulation blocks separated by 5 s (“ramping”). Gray lines show per-fly means (acute: 5–32 trials/fly; ramping: 5–28 trials/fly; 15 flies); the black line indicates the across-fly mean. **Right:** latency to wing movement for the same flies is reduced following recent stimulation exposure (one-sided Wilcoxon signed-rank test). **e. Left:** flies were subjected to ten repeated 500 ms stimulation bouts separated by 3 s. The proportion of trials in which flies performed wing threats decreased across repeated stimulations. Gray lines show per-fly proportions (5–32 trials/fly; 15 flies); the black line shows the across-fly mean. **Right:** mean time spent performing wing threats during the 0.5s period following stimulus onset for the first and tenth stimulation bouts (one-sided Wilcoxon signed-rank test). For (**d**) and (**e**), stimulation was delivered using a 617 nm LED (1 mW/cm²).

We observed the same decrease in latency in freely behaving flies: response latency decreased with increasing stimulus intensity (**Fig. 6d**, median: 165ms vs 110ms). To test the idea that there is an adaptation in the wing response, we stimulated the fly with the same stimulus intensity and found that the change in wing pitch is smaller (**Fig. 6e**, median: 0.0678 vs 0.0228).

### CL062 neurons integrate heterogeneous and lateralized sensory information

In a population-level threshold model, individual CL062 neurons can receive distinct sensory inputs, with behavior emerging from the collective recruitment of the population rather than the activity of any single neuron. To test this idea, we examined the sensory pathways presynaptic to CL062 neurons. Previous work showed that CL062 neurons respond to *Drosophila* pulse song^52^, suggesting that they integrate socially relevant sensory signals. Most direct inputs to CL062 originate from ipsilateral neurons in the central brain (**Fig. 7a**).

**Figure 7.**
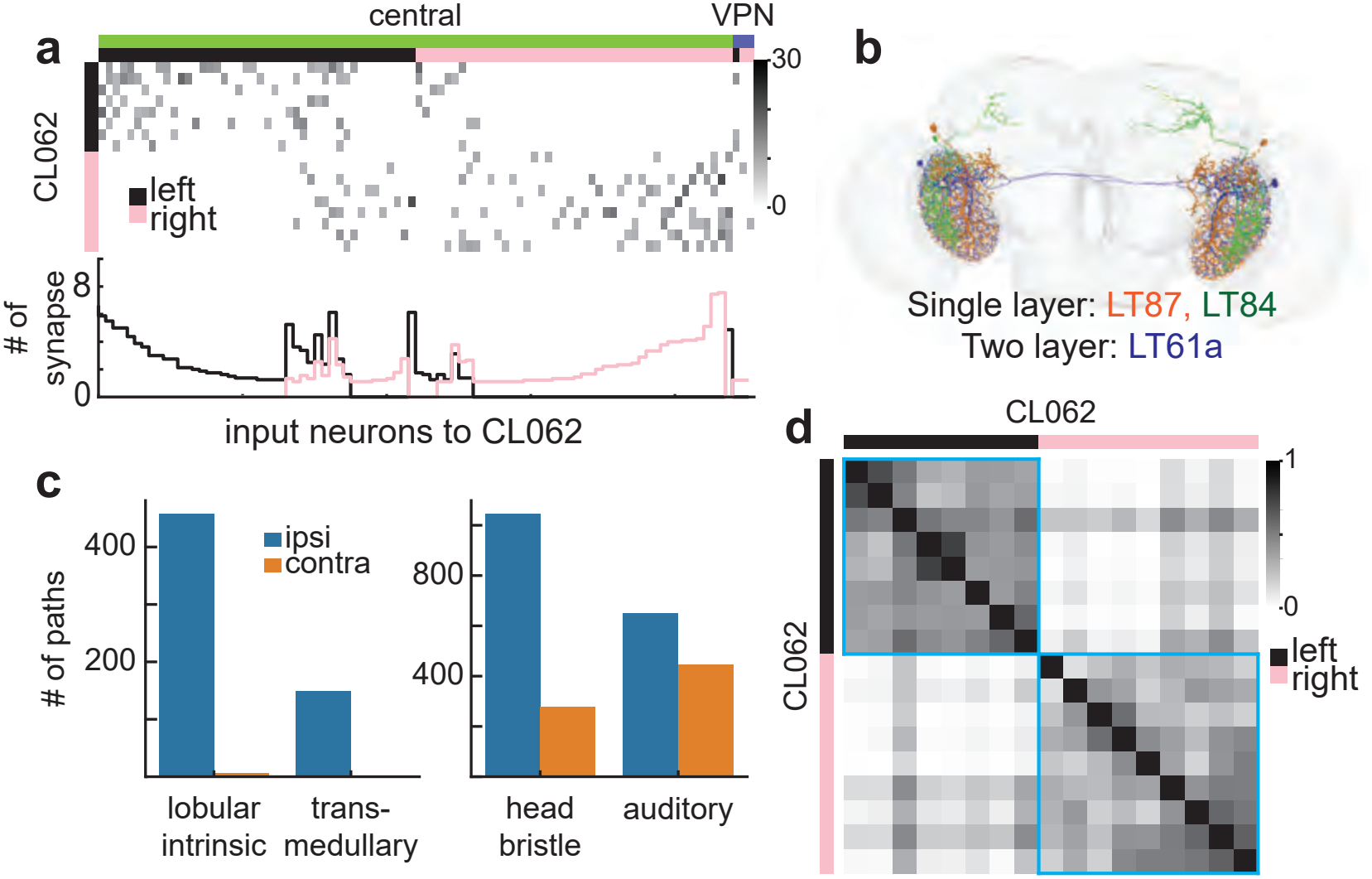
CL062 neurons receive predominantly ipsilateral sensory input with partial modular organization. a. Top: adjacency matrix showing presynaptic partners (columns) to CL062 neurons (rows) at a threshold of ≥10 synapses per connection. **Bottom:** Most input neurons provide ipsilateral input to CL062. **b.** Visual projection neurons identified in (**a**) include two classes of lobula tangential neurons, LT87 and LT84. An additional lobula tangential class, LT61a, is indirectly connected to CL062 neurons. **c.** Many sensory neurons reach ipsilateral CL062 neurons. **Left:** number of ipsilateral and contralateral paths from optic lobe neurons to ipsilateral and contralateral CL062 neurons through 2-edge paths. **Right:** number of ipsilateral and contralateral paths from head bristle and auditory neurons to ipsilateral and contralateral CL062 neurons through 3-edge paths. **d.** Similarity of sensory input profiles across CL062 neurons reveals a limited degree of modular organization. All connectomic analyses were performed using a threshold of ≥10 synapses between connected neuron pairs, and equivalent conductance was calculated only between neurons connected under this criterion.

CL062 neurons receive visual input through two types of lobula tangential neurons, LT84 and LT87 (**Fig. 7a,b**), whose physiological properties remain unknown. In addition, CL062 neurons receive indirect input from numerous visual pathways (**Fig. 7-S1a,b**). Visual inputs are strongly biased toward the ipsilateral side (**Fig. 7c**). Consistent with previous physiological observations, CL062 neurons also receive widespread auditory input through two intervening synapses (**Fig. 7-S1c**), with a more modest ipsilateral bias than that observed for visual input. Furthermore, CL062 neurons receive mechanosensory input from head bristle neurons (**Fig. 7c**). In contrast, we found little evidence for olfactory or gustatory input despite the importance of these modalities in other aggression-promoting circuits ^10,53–56^.

Although CL062 neurons are morphologically similar and have homogeneous effects on behavior, their sensory inputs are not identical. Some neurons receive relatively stronger visual input, whereas others receive relatively stronger auditory or mechanosensory input (**Fig. 7-S1d**). Pairwise comparisons of input patterns revealed clear segregation between ipsilateral and contralateral neurons and more modest differences among neurons on the same side (**Fig. 7d**).

Thus, individual CL062 neurons appear to sample partially distinct combinations of sensory features.

This organization is well suited for a distributed rise-to-threshold mechanism. Rather than triggering behavior independently, visual, auditory, and mechanosensory signals can recruit different subsets of CL062 neurons. The strong lateralization of these inputs further suggests that CL062 recruitment encodes not only the presence of a nearby conspecific but also its spatial location.

### A distinct downstream pathway transforms population activity into motor output

Our results suggest that action initiation depends on coordinated recruitment across the CL062 population. An important unanswered question is how this population-level signal is converted into behavior once the threshold for initiation has been crossed. One possibility is that CL062 activity converges with other pathways that promote aggressive actions, such as pC1d/e and aIPg, onto a common downstream circuit that implements behavioral initiation.

Alternatively, CL062-derived signals may be propagated through a distinct downstream pathway dedicated to transforming CL062 population activity into action. To distinguish between these possibilities, we analyzed downstream connectivity using the electron microscopy connectome. Consistent with previous work ^38^, we found that CL062 functions largely independently of aIPg neurons. However, as reported by a recent large scale connectivity study^57^, pC1d/e neurons also connect directly to descending neurons (DNs), and the pattern of pC1d/e-DN connectivity more closely resembles CL062-DN connectivity than does the aIPg pathway. CL062 and pC1d/e converge onto a subset of shared DNs while also targeting distinct descending pathways (**Fig. 8a,b**). To quantify this overlap, we computed a bias index that measures the relative strength of CL062 and pC1d/e input received by each DN. DNs span the full continuum from exclusively CL062-driven to exclusively pC1d/e-driven, indicating partial but incomplete convergence.

**Figure 8.**
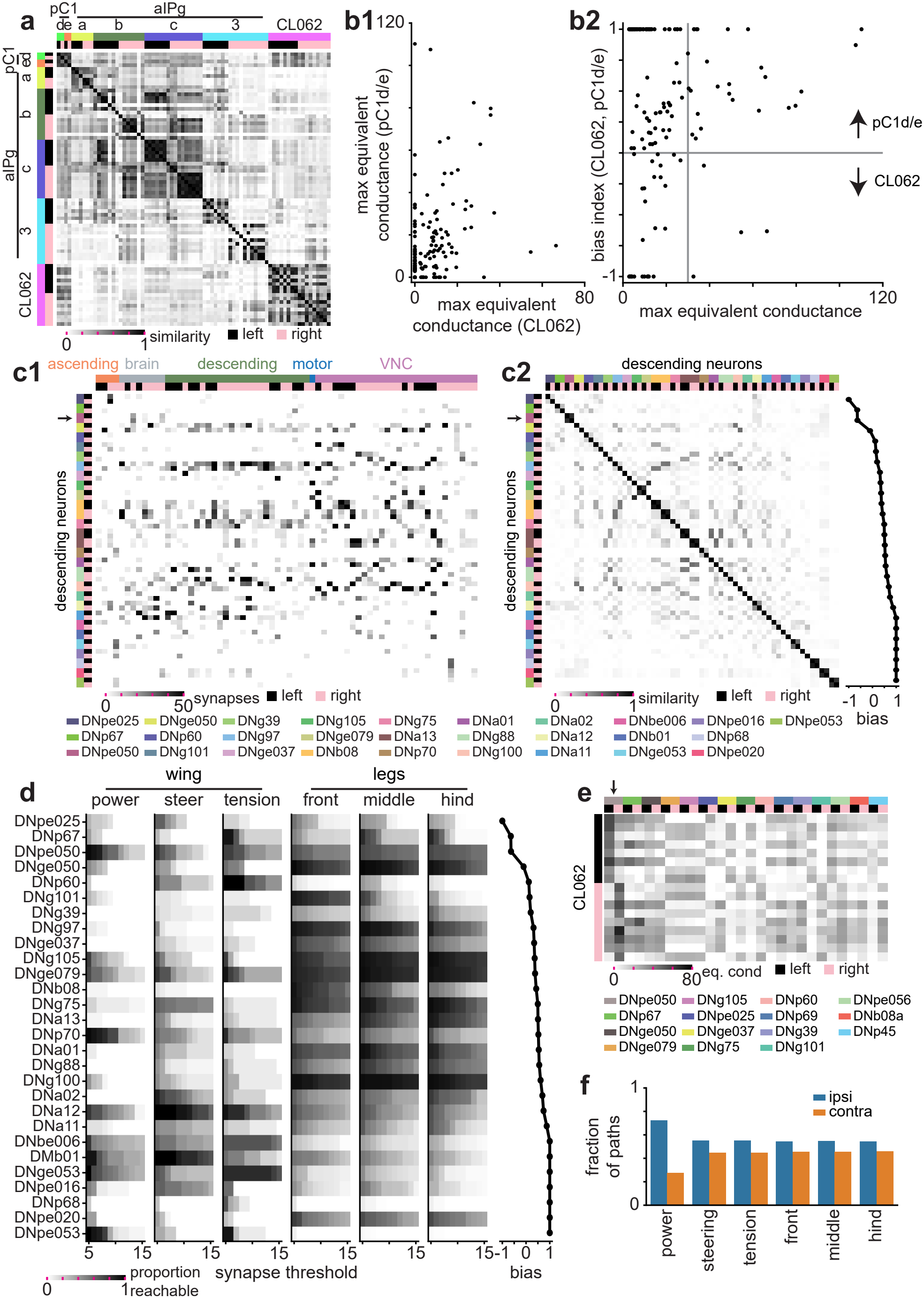
CL062 and pC1d/e converge on overlapping motor outputs through largely distinct descending pathways. **a.** Cosine similarity in two stage connectivity (see methods for equivalence conductance calculation) shows moderate similarity between CL062 and pC1d/e. Based on 379 DNs with >10 synapses with one of presynaptic neurons. **b1.** 145 DN classes can be reached by either pC1d/e or CL062 neurons; many are reachable from both CL062 and pC1d/e. **b2**. DN classes show a bias in connectivity toward either CL062 or pC1d/e. Each point represents a single DN class. **c.** The strongest connecting DN classes (>30 in **b2**) are sorted by their bias towards CL062 vs pC1d/e. **c1.** These DN classes connect to ascending, central brain, descending, ventral nerve cord (VNC) interneurons, and a sparse set of motor neurons (subset shown: neurons shared by ≥5 DNs). **c2.** Postsynaptic connectivity is modular across DN classes (see Figure 8**-S1**), and DN classes biased toward CL062 show little similarity to those biased toward pC1d/e. **d.** Despite differences in downstream connectivity, subsets of DN classes across the bias spectrum can reach wing and/or leg motor neuron pools through two-layer pathways across multiple synapse thresholds. **e.** Among DN classes most strongly biased toward CL062, DNpe050 is highly connected to all ipsilateral CL062 neurons and to most contralateral CL062 neurons. **f.** DNpe050 exhibits more pathways to ipsilateral than contralateral motor neuron pools and shows limited similarity in immediate postsynaptic connectivity compared to DN classes biased toward pC1d/e (arrows in **C**). All connectomic analyses for C-F were performed using a threshold of ≥5 synapses between connected neuron pairs, and equivalent conductance was calculated only between neurons connected under this criterion.

If these shared DNs acted as a common action-initiation pathway, one might expect their downstream connectivity to converge onto similar targets. Instead, DNs receiving similar mixtures of CL062 and pC1d/e input exhibit remarkably different downstream connectivity (Fig. 8C). Likewise, organizing DNs according to their downstream targets does not reveal a large cluster of neurons receiving balanced input from both pathways (**Fig. 8S1**). Thus, although CL062 and pC1d/e partially converge at the level of descending neurons, their signals remain segregated as they propagate through downstream circuits.

We next asked how downstream circuits transform CL062 population activity into directed motor output. One possibility is that distinct aggression pathways remain segregated and control separate motor programs. Alternatively, different pathways may converge onto a common set of descending neurons that influence multiple motor outputs. To distinguish between these possibilities, we examined whether descending neurons (DNs) that receive input from CL062 or pC1d/e preferentially target either wing- or leg-associated motor pathways. We found little evidence for such segregation (**Fig. 8d**). Many DNs were strongly connected to both wing and leg motor circuits, suggesting that the distinction between these pathways does not arise through dedicated wing- versus leg-specific descending channels.

The population-threshold model implies that at least one downstream neuron must integrate activity across many CL062 neurons. As reported in earlier studies^38,58^, DNpe050 is a particularly attractive candidate because it receives input from nearly all CL062 neurons (**Fig. 8e**). Moreover, the connectivity is strongly asymmetric: DNpe050 receives substantially stronger input from ipsilateral than contralateral CL062 neurons. This asymmetry is preserved downstream, as DNpe050 projects more strongly to ipsilateral motor pools than to contralateral motor pools (**Fig. 8f**). These features place DNpe050 in a position to both detect population recruitment within CL062 and preserve the directional information encoded by unilateral CL062 activation. Thus, rather than acting as a simple relay, DNpe050 may function as part of a downstream decoder that converts population-level recruitment within CL062 into directed motor actions.

Taken together, these results suggest that CL062 activity is not simply absorbed into a common aggression network. Instead, signals generated by the CL062 population propagate through a largely distinct set of downstream pathways. Such an organization is consistent with the idea that CL062 implements a specialized action-initiation signal whose transformation into movement occurs within dedicated downstream circuitry rather than within a generic aggression command pathway.

### A population-threshold model explains action initiation, latency, and behavioral variability

Recent work in males^58^ suggests that much of the behavioral output downstream of CL062 neurons is mediated by a small set of downstream neurons. Together with our findings that multiple CL062 neurons must be recruited to elicit behavior and that sustained CL062 activity precedes behavioral initiation, this suggests that downstream circuits convert population activity within CL062 into a probabilistic decision to act. We therefore sought to identify the computation that links CL062 activity to action initiation.

We considered two alternative models. In the first, behavior is initiated when a sufficient number of CL062 neurons independently exceed a spike threshold within a temporal window *W*determined from the median spike-to-behavior latency measured in **Fig. 2D** (**Fig. 9a**, top). We refer to this as the **cell-threshold model**. This model is motivated by the heterogeneous sensory inputs received by individual CL062 neurons and assumes that multiple neurons must be simultaneously active before an action can be initiated. In the second model, behavior depends only on the total number of spikes emitted by the population, irrespective of how those spikes are distributed across neurons (**Fig. 9a, bottom**). We refer to this as the **total-spike model**.

**Figure 9.**
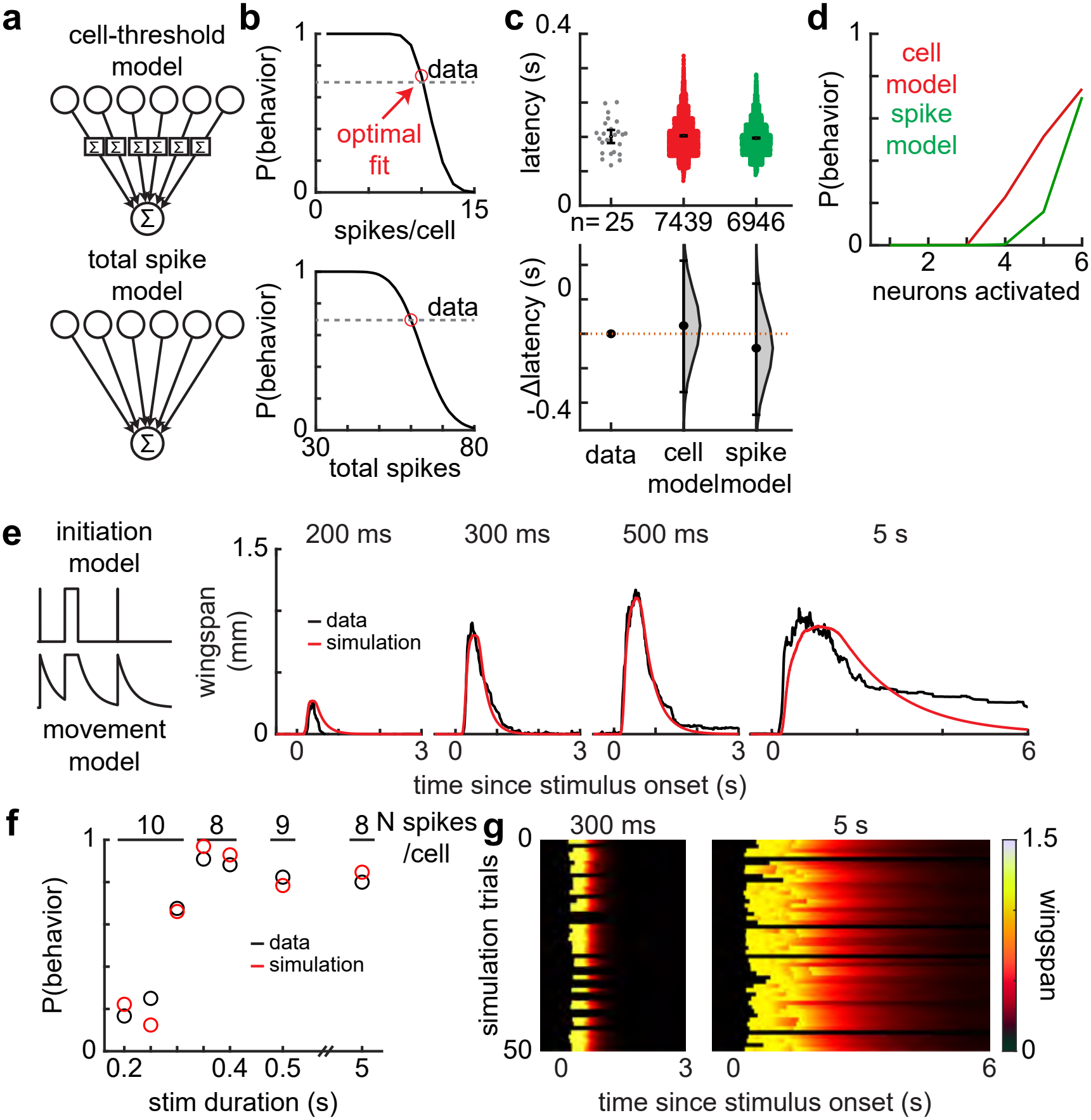
A computational model captures movement onset timing and trial-to-trial variability. **a.** Schematic of two candidate movement initiation models. In the cell-threshold model, a postsynaptic neuron receives convergent input from six ipsilateral CL062 neurons. Each presynaptic neuron contributes to activation only if it produces at least N spikes within a 206 ms temporal integration window (defined from Figure 2). Movement is initiated when this criterion is met by at least four of the six presynaptic neurons. In the alternative total-spike model, movement is initiated when the total number of spikes across all CL062 neurons within the integration window exceeds N. **b.** Simulated probability of observing a behavioral response as a function of the per-cell spike threshold (N) for the cell-based model and the total spike threshold for the spike-sum model. The threshold that best matches the empirically observed proportion of trials with behavior is indicated by a red circle (N=10, N=60 spikes). Simulations (10,000 iterations) were based on 300 ms stimulation bouts. **c.** Using the thresholds determined in (**b**), both models predict the latency from first spike to movement onset for trials with behavior. **d.** However only the cell-threshold model still predicts the presence of behavior when decreasing the number of activated neurons from 6 to 4 while using the fitted thresholds to mimick Sparc experiments. **e.** Full movement model incorporating the cell-based initiation rule from (**b**). Movement initiates when at least four of six CL062 neurons each fire ≥N spikes within a 206 ms integration window. Subsequent movements require a reduced per-neuron spike threshold (N_s_). Each movement produces an increase in wingspan to a fixed amplitude (A), followed by exponential decay with decay rate (α). Model parameters θ = (N, N_s_, A, α) were fit using coordinate descent. **f.** simulations (1000 iterations) using fitted parameters reproduce the empirically measured proportion of trials with behavior across stimulus conditions. The per-neuron spike threshold required for movement initiation decreases with increasing stimulus duration. **g.** 50 example simulations for 300 ms and 5 s stimulation illustrate trial-to-trial variability.

Both models could be parameterized to reproduce the overall probability of behavioral responses (**Fig. 9b**) and the latencies from the first spike to movement onset in the 300-ms stimulation trials (**Fig. 9c**). The best-fitting thresholds were approximately 10 spikes per neuron (**cell-threshold model**) or 60 spikes in total (**total-spike model**) within a 206-ms integration window. They differ, however, in what they predict when only some of the CL062 neurons are active, as in our SPARC experiments (**Fig. 9d**). With the thresholds held fixed, the cell-threshold model predicted behavior when four of the six neurons in a hemisphere were active (P = 0.18 for the 5 s stimulus, rising to 0.48 for five neurons), whereas the total-spike model predicted almost none (P = 0.00 and 0.06). Neither model predicted behavior with three or fewer neurons. Thus, a rule requiring coordinated recruitment across several CL062 neurons, rather than a threshold on total population activity, better accounts for the neuron number required for behavior observed in our SPARC experiments.

In addition to probabilistic behavioral initiation, the CL062 pathway exhibits two forms of short-term plasticity. First, once behavior has been initiated, it can be maintained at lower firing rates than those required for initiation (**Fig. 2**). Second, recent stimulation reduces the latency of subsequent behavioral responses (**Fig. 6**). To capture these observations, we extended the model to include a gated leaky integrator with separate thresholds for behavioral initiation and maintenance and allowed the effective spike threshold to vary across stimulus histories (**Fig. 9e**). The resulting model required only a modest reduction in threshold, from approximately 10 spikes per neuron to 8 spikes per neuron, consistent with a short-term sensitization process that facilitates behavioral initiation (**Fig. 9f**).

The model also reproduced the trial-to-trial probability of behavioral responses and the occurrence of failures to respond (**Fig. 9f,g**). Importantly, no additional source of behavioral noise was required. Stochasticity emerged naturally from variability in CL062 spiking, indicating that probabilistic action initiation can arise from the interaction between noisy neural activity and thresholded downstream integration.

Together, these results suggest that CL062 neurons participate in a distributed rise-to-threshold mechanism for action initiation. Action probability, behavioral latency, and trial-to-trial variability are governed not simply by the total activity of the population but by the coordinated recruitment of multiple CL062 neurons.

## Discussion

The results presented here suggest that CL062 neurons implement a population-level mechanism for probabilistic action initiation. Rather than controlling specific aggressive actions through individual neurons, CL062 neurons function collectively, with behavior emerging only when enough neurons are recruited and their activity is sustained beyond a threshold. This distributed computation is supported by heterogeneous sensory inputs that converge onto the CL062 population, allowing multiple sensory features to influence action probability. At the same time, strong lateralization of both sensory inputs and behavioral outputs preserves spatial information, enabling actions to be directed toward nearby conspecifics. Together, these findings support a model in which CL062 neurons operate as a rapid sensorimotor pathway that converts diverse sensory information into stochastic but reliable behavioral actions, distinct from the circuits that regulate longer-timescale aggressive state.

### Action Initiation Emerges from Coordinated Recruitment of the CL062 Population

Natural behaviors are composed of discrete actions that occur probabilistically, yet the neural mechanisms that determine whether and when an action is initiated remain poorly understood. Our results identify a population-level mechanism linking neural activity to action probability and timing. Specifically, we find that CL062 neurons act collectively and that behavioral initiation is best explained by a distributed threshold computation in which multiple neurons must independently achieve sustained activity before an action is released.

Several observations support this view. CL062 neurons are anatomically similar, exhibit homogeneous electrophysiological responses to optogenetic stimulation, and fail to elicit behavior when activated individually or in small subsets. Furthermore, activation of six to seven CL062 neurons produces behavioral responses similar to those observed when all eight neurons are activated previously, suggesting that behavioral output depends primarily on the extent of population recruitment rather than the identity of particular neurons. The SPARC experiments, in which small subsets of neurons are activated, revealed a sharp threshold: activation of fewer than four neurons within a hemisphere was generally insufficient to elicit behavior, whereas greater recruitment dramatically increased behavioral probability. Moreover, increasing recruitment did not selectively gate distinct actions, as previously proposed^36^, both thrust and wing movement required the same number of neurons.

Comparison of alternative models provided additional support for a population-threshold mechanism. Although both a total-spike model and a cell-threshold model could reproduce overall behavioral probabilities, only the cell-threshold model simultaneously explained the SPARC results and the observed latency distributions. In this model, action initiation depends not on the total number of spikes emitted by the population, but on the number of neurons that independently exceed a spike threshold within a critical time window. Thus, the relevant decision variable appears to be population recruitment rather than pooled activity. Such a computation could be implemented by downstream neurons that preferentially detect coincident input from multiple CL062 neurons. DNpe050 is a particularly attractive candidate because it receives input from nearly all CL062 neurons, exhibits strong ipsilateral bias, and projects to motor circuits controlling both wings and legs. Although DNpe050 is unlikely to act alone, its connectivity is consistent with a role in transforming population recruitment into motor output. Together, these findings suggest that CL062 neurons form a homogeneous action-initiation population whose collective activity governs the probability and timing of behavioral initiation. Rather than encoding specific aggressive actions, the population appears to implement a distributed, quorum-like threshold that converts neural activity into probabilistic behavioral decisions.

### Heterogeneous and Lateralized Sensory Inputs Shape Action Probability and Direction

A population-threshold mechanism allows individual neurons to sample different sensory features while contributing to a common behavioral decision. Consistent with this idea, CL062 neurons receive heterogeneous visual, auditory, and mechanosensory inputs. Visual input arrives primarily through lobula tangential neurons, auditory information through a separate pathway, and mechanosensory information from head bristle neurons. Individual CL062 neurons also differ modestly in the relative strength of these inputs, suggesting that they sample partially distinct sensory features rather than functioning as redundant copies of one another.

A population-threshold mechanism allows individual CL062 neurons to contribute one piece of evidence that is integrated across population to drive behavioral decisions. Different sensory cues can recruit different subsets of CL062 neurons, but behavior occurs only when activity becomes sufficiently widespread across the population. Visual, auditory, and mechanosensory signals therefore act as partially independent evidence that raises the probability of crossing the action-initiation threshold rather than directly triggering specific actions. Such an architecture is well suited for the noisy, transient, and modality-specific signals generated by nearby conspecifics because it reduces the likelihood that noise within a single sensory pathway will prematurely trigger behavior.

The sensory inputs to CL062 are also strongly lateralized. Visual and mechanosensory pathways, and to a lesser extent auditory pathways, exhibit a pronounced ipsilateral bias. Consequently, recruitment of the CL062 population carries information not only about the presence of a nearby conspecific but also about its spatial location. This spatial information is preserved in behavioral output: flies in which most activated CL062 neurons were confined to one hemisphere produced ipsilaterally biased wing threats and thrusts. Thus, the extent of recruitment appears to determine the probability of action initiation, whereas the side of recruitment determines its direction.

Interestingly, the behavioral lateralization is stronger than expected from anatomy alone. Although DNpe050 receives stronger ipsilateral input, it retains contralateral connections and projects to motor pools on both sides. This suggests that directionality emerges not simply from connectivity but from the rules by which downstream neurons integrate CL062 activity. Small anatomical asymmetries may therefore be amplified by the threshold nonlinearity itself. Within this framework, asymmetric recruitment and population-level thresholding jointly determine both whether an action occurs and where it is directed.

### Parallel Aggression Circuits Control State and Action on Different Timescales

Our results suggest that CL062 neurons occupy a different computational role from previously described pC1/P1 aggression circuits. Whereas pC1/P1 neurons establish persistent internal states that bias aggressive behavior over minutes and influence a broad range of social and reproductive behaviors^6,16,17,59^, CL062 neurons operate on a much faster timescale. CL062 neurons receive direct visual, auditory, and mechanosensory inputs, elicit behavioral responses within hundreds of milliseconds, and do not induce persistent changes in aggressive state. Instead, CL062 activity rapidly increases the probability that an action will be initiated, and only while activity remains elevated.

These observations support a division of labor between parallel aggression pathways. Persistent aggression circuits regulate an animal’s longer-term propensity to behave aggressively, whereas the CL062 pathway controls the initiation of individual actions in response to immediate sensory conditions. Within this framework, pC1/P1 circuits establish the behavioral context in which aggression is likely to occur, while CL062 neurons participate in a population-level threshold mechanism that determines whether and when a particular action is executed.

The two pathways are not independent. Connectomic studies reveal multiple points of interaction, including shared descending neurons and connections at several circuit layers. These interactions may allow internal state signals to modulate recruitment of the CL062 population and thereby influence action probability without directly specifying the resulting behavior. More broadly, these findings suggest that aggression is organized not around neurons dedicated to specific actions, but around circuits operating on different timescales. Such an architecture allows immediate sensory information and slower internal-state signals to jointly shape probabilistic action initiation.

## Conclusion

Rise-to-threshold models based on firing rates, accumulated sensory evidence, or low-dimensional neural population dynamics have been successful in explaining behavioral variability^19–21,32–35^. In these models, noise perturbs a continuously varying decision variable, altering the time at which it reaches a behavioral boundary. Our results suggest a different implementation of the same general principle. Rather than relying on the magnitude of a single neural signal, the relevant decision variable appears to be the number of neurons within a population that achieve sustained activation. Action initiation is therefore determined not by total activity, but by whether enough neurons independently cross a local threshold within an integration window. Under this scheme, stochasticity arises naturally because trial-to-trial fluctuations in the recruitment of individual neurons determine whether the population threshold is reached. The resulting computation retains the conceptual simplicity of classical rise-to-threshold models while providing a mechanism by which heterogeneous sensory features can be integrated into a common behavioral decision. More broadly, our findings suggest that population recruitment, rather than firing rate or accumulated evidence alone, may constitute an important decision variable for probabilistic action selection in natural behavior because such a mechanism is particularly well suited for behaviors assembled from multiple discrete actions.

## Acknowledgment

We would like to acknowledge the members of Bhandawat lab for discussions and for carefully reading the manuscript. This research was supported by RO1DC015827 (VB), RO1NS097881 (VB) and an NSF CAREER award (IOS-1652647 to VB), and an NIH F31NS120835-02 (LT).

## Author contributions

VB: Conceptualization; Supervision; Funding acquisition; Writing; analysis. LT: Conceptualization, Experimentation, Analysis, Writing.

## Data availability statement

Data that support the findings in this paper will be made available using a public database at the time of publication.

## Ethics statement

All experiments were performed using the fruit fly *Drosophila melanogaster*, an invertebrate species not subject to vertebrate animal care regulations or institutional animal protocol approval. Flies were maintained and handled in accordance with institutional guidelines and standard laboratory practices.

## Legends for Videos

Video S1. Whole-cell patch-clamp and optogenetics setup with light delivery through the objective on a head tethered fly drive wing movement; Related to Figure 1.

Video S2. Optogenetic activation of 6 CL062 neurons on the left hemisphere and zero on the right drives left directed wing threats and thrusts; Related to Figure 4.

## Methods

### Key resources table

| REAGENT or RESOURCE | SOURCE | IDENTIFIER |
|---|---|---|
| Chemicals, peptides, and recombinant proteins |  |  |
| All trans-Retinal | Sigma-Aldrich (MilliporeSigma) | Cat# R2500-1G |
| Rabbit anti-dsRed | Takara | Cat# 632496; RRID: AB_10013483 |
| mouse anti-NC82 | DSHB | Cat# nc82; RRID: AB_2314866 |
| Alexa 488 anti-chicken | Thermo Fisher Scientific (Invitrogen) | Cat# A11039, RRID: AB_2534096 |
| Alexa 568 anti-rabbit | Thermo Fisher Scientific (Invitrogen) | Cat# A11036, RRID: AB_10563566 |
| Alexa 633 anti-mouse | Thermo Fisher Scientific (Invitrogen) | Cat# A21050, RRID: AB_2535718 |
| Vectashield | Vector Laboratories | Cat# H-1000; RRID: AB_2336789 |
| Deposited data |  |  |
| Data | This paper | To be decided during the publication process |
| Experimental models: Organisms/strains |  |  |
| *D. melanogaster*: w[1118]; P(y[+t7.7] w[+mC]=R22D03-p65.AD)attP40 | Bloomington Drosophila Stock Center | BDSC: 69869; FlyBase: FBst0069869 |
| *D. melanogaster*: w[1118]; P(y[+t7.7] w[+mC]=R20E08-GAL4.DBD)attP2 | Bloomington Drosophila Stock Center | BDSC: 69771; FlyBase: FBst0026818 |
| *D. melanogaster*: w[1118] P(y[+t7.7] w[+mC]=20XUAS-IVS-CsChrimson.mVenus)attP18 | Bloomington Drosophila Stock Center | BDSC: 55134; FlyBase: FBst0055134 |
| *D. melanogaster*: TI[20XUAS-SPARC2-D-Syn21-CsChrimson::tdTomato-3.1]CR-P40 | Bloomington Drosophila Stock Center | BDSC: 84143; FlyBase: FBti0207578 |
| *D. melanogaster*: y[1] w[67c23] P[y[+t7.7] w[+mC]=20XUAS-IVS-phiC31]attP18 | Bloomington Drosophila Stock Center | BDSC: 84153; FlyBase: FBti0207585 |
| y[1] w[67c23] para[MI08578-GFSTF.0] Mi{PT-GFSTF.0}MI08578a Mi{PT-GFSTF.0}MI08578b | Bloomington Drosophila Stock Center | BDSC: 91528; FlyBase: FBst0091528 |
| w[1118] P{y[+t7.7] w[+mC]=10XUAS-IVS-Syn21-Chrimson-tdT-3.1}attP18; P{w[+mW.hs]=GawB}NP0225/CyO | Bloomington Drosophila Stock Center | BDSC: 240662; FlyBase: FBtp0125504 |
| Software and algorithms |  |  |
| MATLAB r2022a | MathWorks | RRID: SCR_001622 |
| Python v3.8.17 | Anaconda (distributor) | RRID: SCR_008394 |
| DeepLabCut v2.3.5 | Mathis et al., 2018<sup>60</sup> | https://github.com/DeepLabCut/DeepLabCut RRID: SCR_021391 |
| Natverse and other connectome-related packages | Bates et al.<sup>61</sup> | https://natverse.org/ |
| Psychtoolbox 3.0 | Brainard<sup>62</sup>; Kleiner, Brainard, Pelli<sup>63</sup> | http://psychtoolbox.org/ |
| DMD acquisition code and DLT triangulation GUI | This study | https://github.com/bhandawatlab/DMDOptogeneticsExperiments |
| Analysis code and algorithms (behavior analysis, and connectomics) | This study | To be decided during the publication process |

### Experimental model and subject details

Flies were raised in 50 mL bottles of glucose media (Archon Scientific D2) placed in incubators set at 25°C (60% humidity) on a 12hr dark/ 12hr light cycle. After 2-3 days of setting the cross, parents were removed, and a small sprinkle of active dry yeast was scattered on the bottom of the bottle. Newly eclosed flies were raised in mixed 4 male + 4 female groups on 10 mL vials of D2 glucose media for control experiments. Retinal flies were raised with the same number of flies and put on food containing all-trans-retinal (0.02% by weight retinal) for optogenetic experiments. All vials were wrapped with aluminum foil to prevent retinal degradation and to keep conditions similar between retinal and control flies. SPARC experiments were performed on 4-day old female flies. All other experiments were performed on 3-day old female flies.

Experimental flies were immobilized using ice prior to placing them into the behavioral arenas/ fly holders.

### SPARC labeling of CL062 neurons

To restrict CL062 neuron number, we crossed UAS-PhiC31; GMRR22D03-AD; GMR20E08-DBD with the dense SPARC2 variant. After each experiment, we performed in vivo dissections and counted labeled neurons using the same epifluorescence microscope as for electrophysiology. Brains were then dissected, fixed, stained, and imaged by confocal microscopy (see **Immunohistochemistry**). Although counts were generally similar, confocal imaging occasionally revealed more neurons than observed in vivo, likely due to immunostaining amplification. We therefore report in vivo epifluorescence counts, which we consider to better reflect the number of functionally activated neurons.

### Free walking behavioral experiments (Figures 4 and 6)

#### Experimental setup

Behavioral experiments were conducted in a modified apparatus as previously described ^38,64^. A schematic of the setup is shown in Figure 4A. Flies were briefly immobilized on ice and placed into a 20 × 10 × 10 mm cuvette, which was horizontally mounted above three 45° mirrors using a 3D-printed holder. The walls and ceiling of the cuvette were coated with Sigmacote (Sigma-Aldrich SL2) to encourage flies to remain on the bottom surface. The entire setup was enclosed in a plastic box with a blackout curtain and maintained at 24.5 ± 1 °C using a heating blanket (Oven Industries 5R1-013). Flies were allowed a 10-minute acclimation period prior to recording.

Video capture and optogenetic stimulation were hardware-triggered using a data acquisition device (National Instruments USB-6001). Optogenetic activation was delivered via a 617 nm LED (Thorlabs M617L3) driven by a current-modulated LED driver (Thorlabs LEDD1B) at 1 mW/cm², calibrated with a photodiode power sensor (Thorlabs S121C). For SPARC experiments, each trial lasted 11 s with illumination between 5–6 s. CsChrimson activation was performed using two protocols: (1) 10 repeated 500 ms stimulations separated by 3 s intervals, and (2) 5 sequential 5 s stimulations of increasing intensity with 5 s inter-stimulus intervals.

Videos were acquired at 100 Hz using two Basler acA1920-150um cameras with 0.2× telecentric lenses (Edmund Optics 63-073). An infrared filter (Hoya R72) was mounted on each lens, and the arena was illuminated using an 850 nm infrared light source. The top camera provided a direct top-down view and two orthogonal side views via mirrors. A second camera captured the bottom view using a mirror positioned beneath the arena.

#### Detection of body parts using DeepLabCut (DLC)

Top camera videos were separated into top and side views. Given the sparsity of behavioral events relative to non-movement frames, we applied K-means clustering followed by random sampling of movement-containing clusters to generate smaller training sets for each fly.

Individual ResNet-50 networks were trained for each of the four camera views using DeepLabCut ^60^with image augmentation via imgaug. After each training round, the network with the lowest mean absolute Euclidean error (MAE) on the test set was applied to the full video.

Frames with feature confidence <0.8 were extracted, clustered via K-means, and added to subsequent refinement rounds.

The final labeled datasets included 628 (top), 476 (left), 557 (right), and 587 (bottom) frames, with 90% used for training. The mean absolute errors for the top, left, right, and bottom networks were 4.19, 5.14, 6.15, and 4.54 pixels, corresponding to 100.56, 123.36, 147.6, and 108.96 μm.

#### Triangulation

A fluorescent microbead mounted on a pulled glass micropipette was manipulated using a micromanipulator (Sutter Instruments MP-225). A custom MATLAB GUI captured images from side and bottom cameras at 125 XYZ positions and performed semi-automated bead detection.

3D positions were reconstructed using direct linear transformation (DLT). Cameras were recalibrated before SPARC experiments. The root mean squared error of calibration was 18.82 μm for standard CsChrimson experiments and 12.82 μm for SPARC experiments.

#### Definition of observables and actions

Using tracked head, thorax, abdomen tip, and left/right wingtips, we calculated speed, slip, and wing pitch while flies walked on the bottom surface. We identified the planes that formed the walls and the bottom by pooling all tracked fly body-part locations and finding a 10x10x20 mm box that best bounds the pooled points against the bottom surface. For each time point, we then define the body (head-thorax-abdomen) vector as the linear least squares vector in the direction from the abdomen to the head. We then calculated the mean perpendicular distance of the fly’s body vector to each plane with the fly assigned to be walking at the bottom when the closest distance is to the bottom plane.

To calculate sideways slip parallel to the bottom plane we first projected the thorax displacement 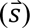 and body orientation 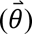 vectors onto the bottom plane.

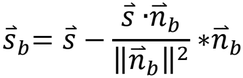

The movement angle φ was defined as the difference between projected body and speed vectors, and slip (S) was computed as:

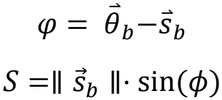

Wing extension angle (θ) were calculated as the angle between the negative body vector 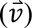 and the thorax-wingtip vector 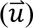:

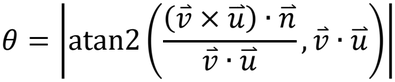

Unilateral and bilateral wing threats were defined based on wing pitches. Bilateral threats occurred when both wing pitches exceeded 45° and the wing offset angle was <10°. Unilateral threats occurred when only one wing exceeded 45° and the wing offset angle was >10°. Thrusts were defined as brief (<200 ms) periods with pre- and post-event speed <1 mm/s and a peak speed >5 mm/s.

#### Analysis and statistical testing

Only time points when flies were on the bottom surface and all necessary body parts were successfully triangulated were included in the analysis. Frames were excluded if any body part had <95% confidence in ≥3 views. For **Figure 4**, wingspan, slip, and wing pitch were unsmoothed, while thrust proportion was smoothed using a 500 ms moving mean. For **Figure 6**, average wingspan and thrust proportion were smoothed with a 100 ms moving mean. Latency was defined as the time from stimulus onset to the first detectable behavioral response. Mean thrust proportion was calculated over the 1 s period following stimulus onset (500 ms on, 500 ms off). Statistical significance was assessed using one-sided Wilcoxon signed-rank tests.

### Head fixed experiments (Figures 1-3, 5, 6)

#### DMD optogenetic stimulation

Optogenetic stimulation was performed using a digital micromirror device (Wintech PRO 4500). The microscope objective (Olympus UMPLFLN40XW, 40× water immersion) was focused on the primary neurites of CL062 neurons. A custom MATLAB GUI defined circular regions of interest (ROIs) with specified x, y, z coordinates and radius, and generated stimulus trains based on pre-calibrated 617 nm light intensity curves.

Behavior was recorded at 100 Hz using two Basler acA1920-150uc cameras with 0.5×, 94 mm lenses (Infinity Photo-Optical InfiniStix 194050), illuminated by an 850 nm infrared LED (Thorlabs M850LP1). Hardware setup, calibration, and control procedures are described in detail in a pervious publication ^38^.

#### Detection of observables using DLC and triangulation

Nine body parts—including head, thorax, first four abdominal stripes, abdomen tip, and left/right wingtips—were tracked from two camera views using a single ResNet-50 network in DeepLabCut (DLC). Frame selection and training followed the same iterative protocol used for free-walking flies. The final network was trained on 852 labeled frames (85% training set) with a mean absolute error of 3.87 pixels (37.15 μm). Triangulation calibration was performed with 89 visible XYZ positions, yielding a DLT root mean squared error of 10.97 μm.

#### Definition of observables and actions

Wing pitch and wingspan were computed from the thorax, first abdominal stripe, and left/right wingtips. Wing pitch was defined as the angle between the wing vector and the negative thorax-to-first-stripe body vector 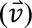. Wingspan was calculated as the distance between wingtips. All measures were baseline-subtracted using the 3s period preceding light stimulation.

#### Whole-cell electrophysiology

All procedures were performed in a dark room with blue filter paper over the dissection microscope light sources. Female flies (3 days post-eclosion) were immobilized on ice, and the head was mounted in a holder cut from plastic filter paper. The head and anterior thorax were stabilized with UV glue, with the anterior brain facing upward. The entire central brain was exposed by removing the cuticle and then a small region of the lateral anterior ventrolateral protocerebrum was de-sheathed for electrode access.

Neurons were visualized under a 780 nm LED (Thorlabs M780F2, M35L01) on an epifluorescence microscope (Olympus ARM) with a 40× water objective (UMPLFLN40XW) and CMOS camera (Hamamatsu Orca-Flash 4.0). CL062 somata were targeted via mVenus expression using a 450 nm LED (CoolLED pE-300ultra).

Patch pipettes were pulled from thin-walled borosilicate glass (WPI TW150F-3) to 8–12 MΩ resistance (∼1 μm tip) and filled with intracellular saline (140 mM K-aspartate, 1 mM KCl, 10 mM HEPES, 1 mM EGTA, 0.5 mM Na₃GTP, 4 mM MgATP; 265–270 mOsm, pH 7.1–7.4).

Membrane potential was recorded in current-clamp mode at 10 kHz (A-M Systems 2400) and low-pass filtered at 5 kHz (Warner Instruments LPF-202A). Cells were included only if they displayed membrane depolarization, wing movement during any optogenetic stimulation condition, and had resting potentials < −25 mV. Input resistance typically ranged 3–6 GΩ.

Cells were included only if they displayed membrane depolarization, wing movement during any optogenetic stimulation condition, and had resting potentials < −25 mV. Input resistance typically ranged 3–6 GΩ. Trials in which the membrane depolarized in response to light but spiking could not be identified in the band-pass-filtered voltage (**Fig. 1-S1B**) were excluded from the spiking analyses.

Action potentials were detected from bandpass-filtered voltage (30–300 Hz, infinite impulse response elliptic filter). For each trial the noise level was estimated as the median absolute value of the filtered trace divided by 0.6745 (a robust estimate of the standard deviation) over the first 5 s of the recording, before the first stimulus. Action potentials were detected as positive peaks that exceeded 3 times this noise level, with a minimum peak width of 1.5 ms and a minimum interval between peaks of 3.3 ms (maximum rate 300 Hz). Events within 10 ms of the start or end of the recording were discarded. To test the dependence of the results on the detection threshold, the analyses were repeated at 2.5, 3.5 and 4 times the noise level (Fig. 1-S1; Fig. 2 S-2). Spike rate was estimated using a 50 ms kernel bandwidth ^65^.

#### Stimulus Protocols

Recording and stimulation were synchronized via a National Instruments USB-6363 DAQ. Each neuron underwent five randomized stimulus routines: (1) full-field duration sweep, (2) full-field intensity sweep, (3) ipsilateral intensity sweep, (4) contralateral intensity sweep, and (5) a 45 s no-stimulus baseline. Full-field duration sweeps consisted of 20 pulses separated by 3 s, starting at 50 ms and increasing by 50 ms per pulse. Intensity sweeps involved five 5 s pulses at 0.5, 0.75, 1, 1.5, and 2 mW/cm², separated by 5 s intervals. Ipsilateral and contralateral sweeps targeted CL062 neurons on the same or opposite hemisphere relative to the recording site. Each fly completed 4–8 stimulus sets or until signal loss.

#### Analysis

In **Figure 1**, membrane time constants (τ) were obtained by fitting smoothed (100 ms median filter) voltage traces to:

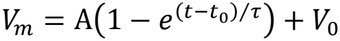

where *A* is maximum membrane change, *V*_0_ is resting potential, *t*_0_ is latency to membrane rise, and *t* is time from stimulus onset.

The first stimulus-evoked spike was the earliest detected event, between 20 ms and 1 s after the membrane depolarization onset (taken from the above fitted exponential), that starts a cluster of events unlikely to occur by chance. For each candidate event we counted the events n in the following 100 ms and compared n with a Poisson distribution whose mean was the product of 100 ms and the event rate of the same trial in the baseline (1.0 to 0.3 s before the onset; number of events plus one, divided by 0.7 s; at least 1 Hz). The first event for which P(N ≥ n) < 0.01 was taken as the first spike; trials without such an event had no first spike.

The wing onset of a trial was the first change point of the baseline-subtracted wingspan that was followed within 5 frames (50 ms) by a wingspan gradient above 0.05 mm per frame (5 mm/s at 100 Hz); frames with a gradient above 0.025 mm per frame were also considered as candidates. Trials without such a point had no wing onset.

The latency between the neural and the behavioral response (**Fig. 2D,E**) was defined as the time from the first spike to the wing onset. The integration window of the computational model (**Fig 9**) is the median of this latency across all 300 ms stimulation trials (206 ms). A trial was classified as a behavior trial in the patch-clamp data (**Fig. 1D**) when the baseline-subtracted wingspan rose by more than 0.75 mm.

In the phase plots (**Fig. 6B**) time zero is the onset of the membrane depolarization. The start of the wingspan rise was the first frame of the final rise to the peak, i.e. the frame after the last frame before the peak at which the trial-averaged wingspan was still within baseline (mean plus the larger of 4 standard deviations or 0.03 mm of the 3 s before time zero). The wingspan peak was the maximum of the trial-averaged wingspan after time zero.

We modeled the transformation from firing rate to wingspan (**Fig. 6C**) as a causal linear filter *h* applied to the firing rate r(t) (in Hz):

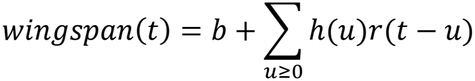

The filter *h* is the first derivative of a Gaussian kernel delayed by *t_d_*.

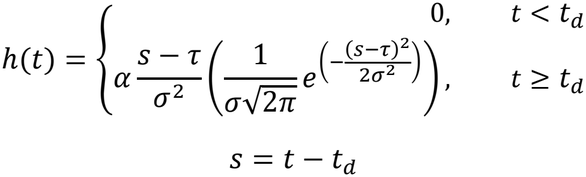

where α is a scaling factor, τ is the position of the zero crossing of the kernel relative to the delay, σ is the width of the Gaussian, b is a constant offset, and t_d is the delay of the response. The delay was a multiple of 10 ms between 0 and 400 ms and was chosen separately for each intensity as the value that gave the lowest root-mean-square error between the predicted and the empirical wingspan. The filter was fitted for each intensity separately. The parameters α, τ, σ and b were estimated by minimizing the squared error with a bounded derivative-free Nelder–Mead simplex algorithm (fminsearchbnd) in MATLAB.

### Connectomics analysis (Figures 7-8)

Analyses in **Figures 7** and **8A–C/E** were performed using the FlyWire v783 full adult female brain dataset ^46,66,67^. Analyses for **Figures 8D/F** utilized the Brain and Nerve Cord (BANC) v626 dataset ^68^. Unless otherwise stated, a threshold of ≥10 synapses were applied.

### Reachability and Pathway Analysis

For reachability and similarity analyses between neuron sets A and B over path lengths up to *N*, we considered all directed paths from A to B. A reduced network was constructed by identifying all unique neurons up to *N* layers upstream of *B*, constraining the *N*th layer to neurons in *A*.

Depth-first search was then used to enumerate all 1–*N*-layer pathways.

### Equivalent Conductance

Edge weights were treated as conductances in a resistor network^38^. For a single path connecting two neurons through edges with weights {*w_i_*}, the path weight was computed as resistors in series:

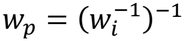

The equivalent conductance between two neurons was obtained by summing the weights of all possible paths:

### Similarity Measures

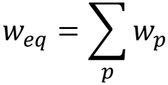

Cosine similarity was used to quantify similarity between neurons in **Figures 7G** and **8A/C**, based on adjacency or equivalent conductance matrices:

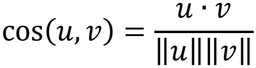

where *u* and *v* are vectors representing the connectivity profile of each neuron.

### Bias Index

For each descending neuron in **Figure 8**, a bias index was calculated as the difference between the maximum equivalent conductance from pC1d/e and from CL062, normalized by their sum:

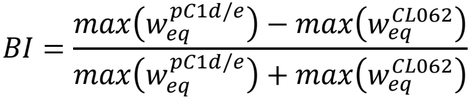

### Computational model (Figure 9)

We considered two models for movement initiation. In the spiking-based model, movement initiation occurs when the total number of spikes across all six neurons within a single hemisphere, integrated over a window of duration *W*, exceeds a threshold *N*:

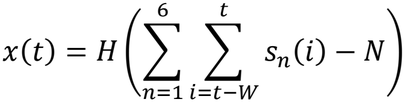

Where *H*(·) denotes the Heaviside function, *s_n_*(*i*) is the empirically derived firing rate of neuron *n* at time *i*, and *W* is the integration window.

In the cell-voting model, movement initiation occurs when at least four of the six neurons within a single hemisphere each produce at least *N* spikes within the integration window:

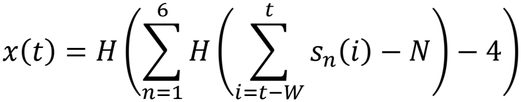

The integration period *W* was defined as the median latency from the first spike to movement onset across all 300-ms stimulation trials. The 300-ms stimulation condition was used because it was the shortest duration that reliably elicited movement.

We employed a Monte Carlo approach for each model by generating 10,000 simulated spike trains from an inhomogeneous Poisson process parameterized by the empirically measured firing rate. Simulations were repeated across a range of thresholds to generate psychometric curves describing the probability of movement. The optimal threshold was defined as the value that best matched the empirically observed proportion of trials resulting in movement.

We modeled the time-varying wingspan *y* as a gated leaky integrator, updated in 1 ms time steps. In each step, the gate was open if at least four of the six neurons in a hemisphere each fired at least *N_t_* spikes within the integration window (206 ms). When the gate was open, the wingspan was set to its maximum, *A*. When it was closed, the wingspan decayed by a factor α per step:

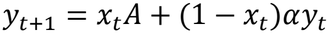

Here *x_t_* = 1 when the gate is open and 0 otherwise. The decay factor α corresponds to a time constant τ = −Δt / ln α.

The spike-count threshold *N_t_* depended on whether movement had started. Before the first behavioral onset, *N_t_*= *N*, so movement initiation followed the cell-voting model with threshold *N*. After the first onset, the threshold dropped to *N_s_*≤ *N*.

This design reflects potentiation of movement that we observed after the first behavioral onset, which had two sources:

1. Longer-timescale movements could be sustained at lower firing rates (**Fig. 2**). The lower post-onset threshold *N_s_* captures this.
2. Movement latency decreased over the intensity sweep (**Fig. 6**). Fitting the parameters separately for each stimulation condition captures this.

The model had four parameters: *θ* = {*A*, *α*, *N_s_*, *N*}.

We employed a Monte Carlo approach, generating 1,000 simulated spike trains per model from an inhomogeneous Poisson process parameterized by the empirically measured firing rates.

Parameter *N* was fit using a grid search over all candidate values. For each *N*, an adaptive grid search was used to optimize *A*, *α*, and *N_s_* by minimizing the root mean square error between the average simulated wingspan trajectory and the empirical trajectory. The optimal *N* for each stimulation condition was chosen to best match the empirical proportion of trials exhibiting behavior.

For the 200- and 250-ms stimulation conditions, the proportion of trials with movement was low (<20%), making the model highly unconstrained. In these cases, we used the parameter set from the 300-ms condition, reasoning that prior to the first behavioral onset, no potentiation effects occur. Using this approach, the model captured both the average wingspan trajectory and the probability of observing behavior across stimulation conditions.

### Estimation statistics

**Fig 1D and 9C** was analyzed using estimation methods to calculate mean, mean differences, and confidence intervals using a MATLAB toolbox (Ho, Tumkaya et al. 2019). Scatter plots show individual data points and corresponding error bars show mean and bootstrapped 95% confidence interval (resampled 10000 times, bias-corrected, and accelerated). 95% confidence interval for differences between means was calculated using the same bootstrapping methods. P-values for the variance were calculated using one-way Anova on all trials. P-values on other figure panels were generated using either Wilcoxon rank-sum or Wilcoxon sign rank tests.

### Immunohistochemistry

Flies were dissected in PBS, fixed in 2% paraformaldehyde for 55 minutes, blocked for 1.5 hours using 5% NGS, incubated in primary antibody in 5% NGS for at least overnight, incubated in secondary antibody in 5% NGS for at least 2 overnights and mounted using Vectashield (Vector Laboratories H-1000). After each step, the tissue was rinsed with PBS followed by 3 x 20-minute wash using 0.5 % Triton-X in PBS. Antibody incubation was performed on a 2D nutating shaker at 4 degrees Celsius. Other steps were performed on a 3D nutator at room temperature. The following primary antibodies were used: chicken anti-GFP (1:400 abcam ab13970), rabbit anti-dsRed (1:400 Takara 632496), mouse anti-NC82 (1:20 DSHB). The following secondary antibodies were used: Alexa 488 anti-chicken (1:400 Invitrogen A11039), Alexa 568 anti-rabbit (1:400 Invitrogen A11036), Alexa 633 anti-mouse (1:400 Invitrogen A21050). Fluorescence images were acquired using a Zeiss LSM700 inverted confocal microscope.

---

**Figure 1 Supplement 1.**
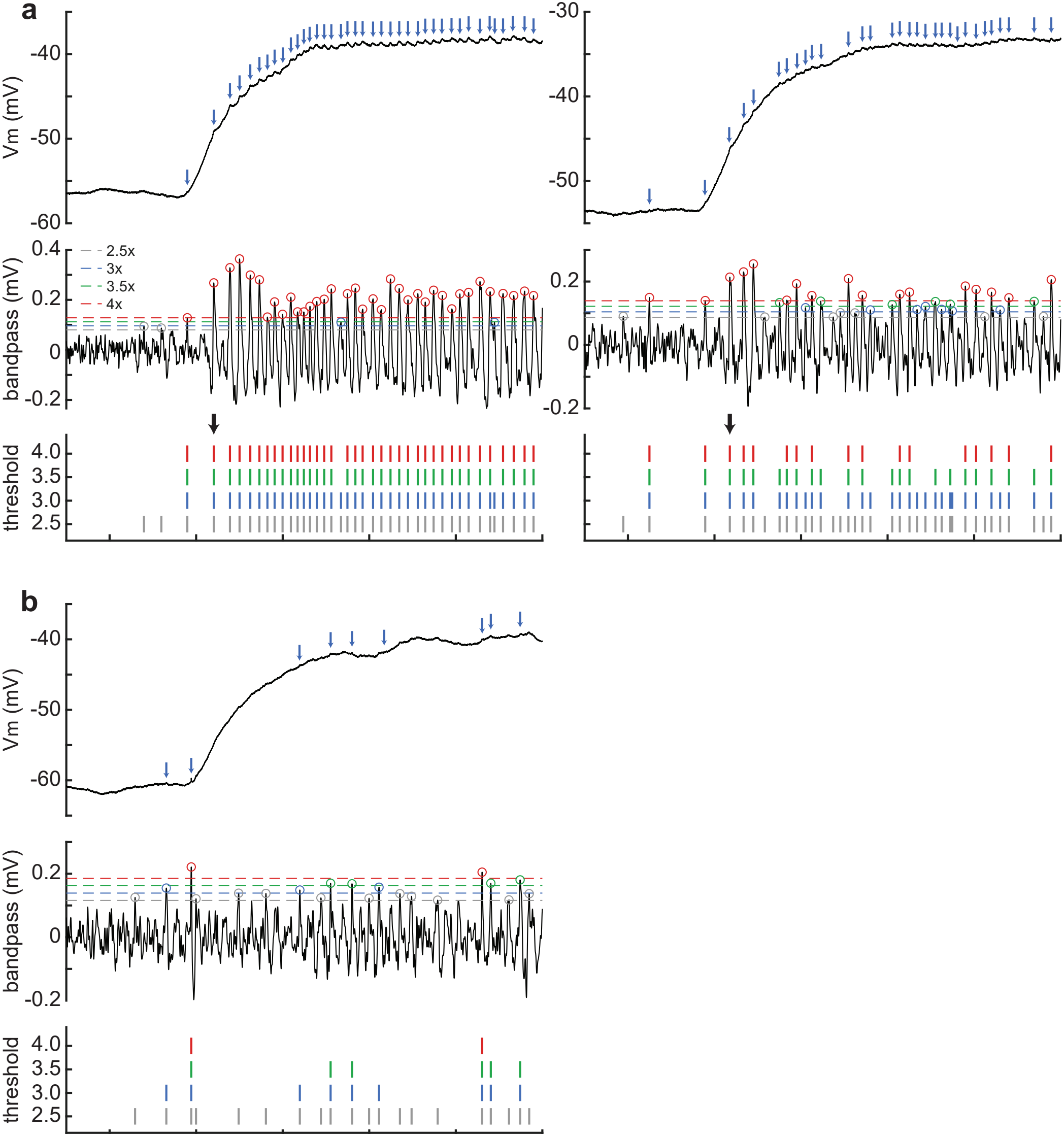
Detection of action potentials. **a.** Two example trials with action potential detection. **Top:** Example 1 second recording of CL062 membrane voltage immediately after optogenetic stimulation. **Middle:** The voltage was bandpassed using an infinite impulse response Elliptic bandpass filter with passband frequencies of 30 Hz and 300 Hz. Action potentials were detected as peaks with a minimum peak height of 3 × the noise level, estimated as median(|x|)/0.6745 of the band-passed trace over the first 5 s of the trial. A full description is in the methods. Excess action potentials detected using decreasing thresholds are labeled in different colors. **Bottom:** Raster plot of spikes detected at different thresholds. Dark arrow indicate location of first spike since stimulus onset. **b.** Same as **a**, but for a cell where we were unable to reliably identify neuronal spiking despite clear membrane depolarization.

**Figure 1. Supplement 2.**
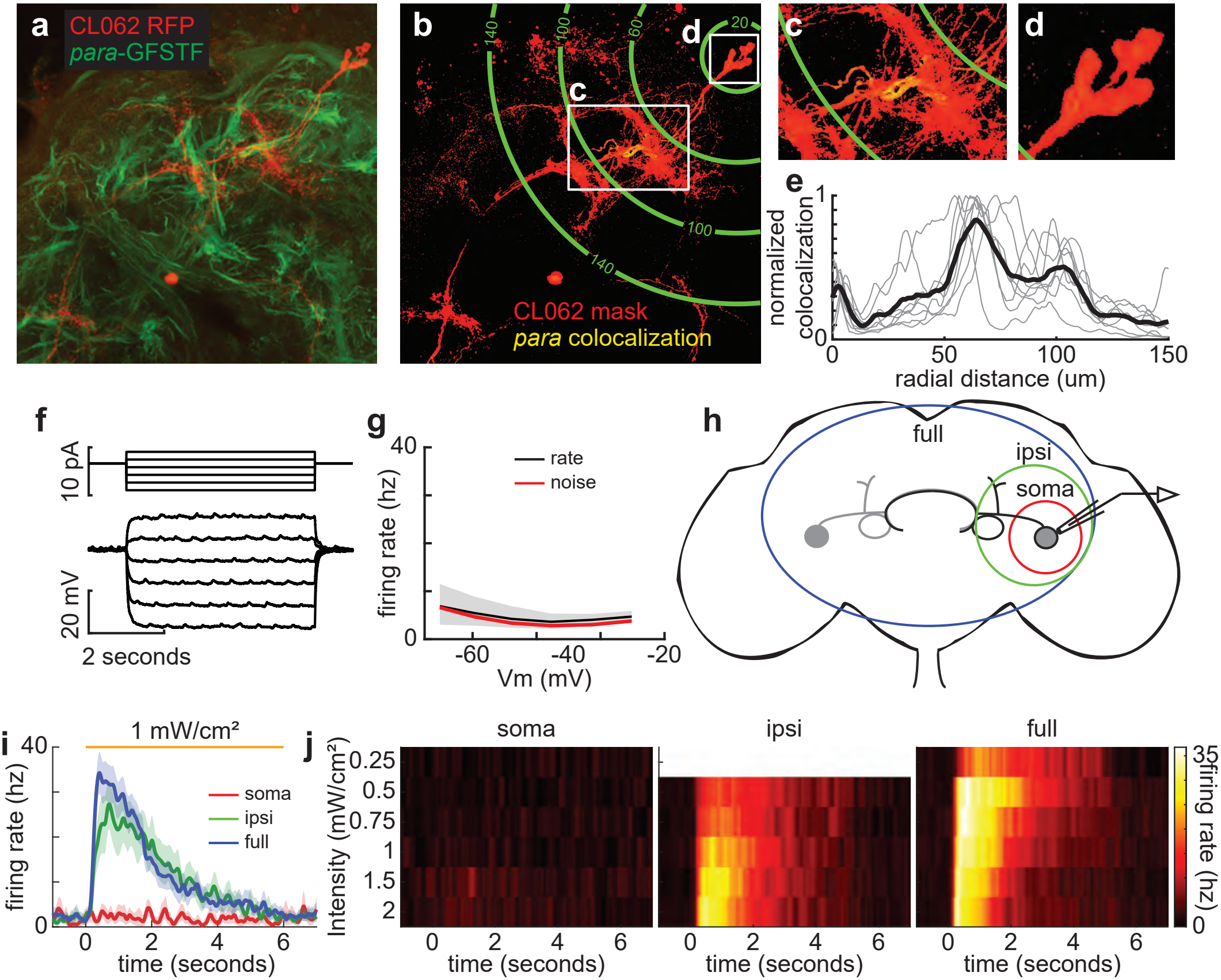
The soma of CL062 is far from the spike initiation zone. **a.** Maximum intensity projection of CL062-split-Gal4 driving UAS-Chrimson88tdt and GFP labeled *para*-GFSTF. **b.** Para colocalization in the CL062 neurons show a high concentration in the clamp (box **c**). Green concentric circles represent the radial distance away from the nominal soma center (box **d**). Zoomed-in views of the two boxed regions are shown in panels **c** and **d**. **e.** The normalized amount of para channel colocalization as a function of radial distance from the nominal soma center for each hemisphere of 4 brains (gray lines) and the mean across the samples (black line). **f.** Voltage responses (bottom) of one CL062 neuron to current steps (top). The current steps were chosen to set the nominal membrane potential to be between −70 mV to −20 mV in 10 mV steps. **g.** Somatic current steps do not evoke action potentials: across 6 cells, the rate of detected events (3× noise) did not exceed the noise-only rate measured on the inverted trace (mean excess 0.78 spikes/s, range −0.40 to 2.20). **h.** Schematic showing DMD-targeting of the soma+primary neurite (red), the ipsilateral hemisphere including the proposed spike initiation zone (green), and the full brain (blue). **i.** Firing rate responses of CL062 neurons following 1 mW/cm² optogenetic stimulation at each of the three regions. Traces show mean +/- 95% bootstrap confidence interval (n = 16 / 4 (soma), 31 / 5 (ipsi), 45 / 9 (full) trials / flies). **j.** Heatmaps of the mean firing rate responses after targeting the soma (left), ipsilateral hemisphere (middle), and the full brain (right) at increasing stimulation intensities (Soma 13–17 trials / 4 flies. Ipsi 19–31 / 3–5, with no ipsi trials at 0.25 mW/cm². Full 43–47 / 9, except 0.25 mW/cm²: 15 / 4).

**Figure 2 Supplement 1.**
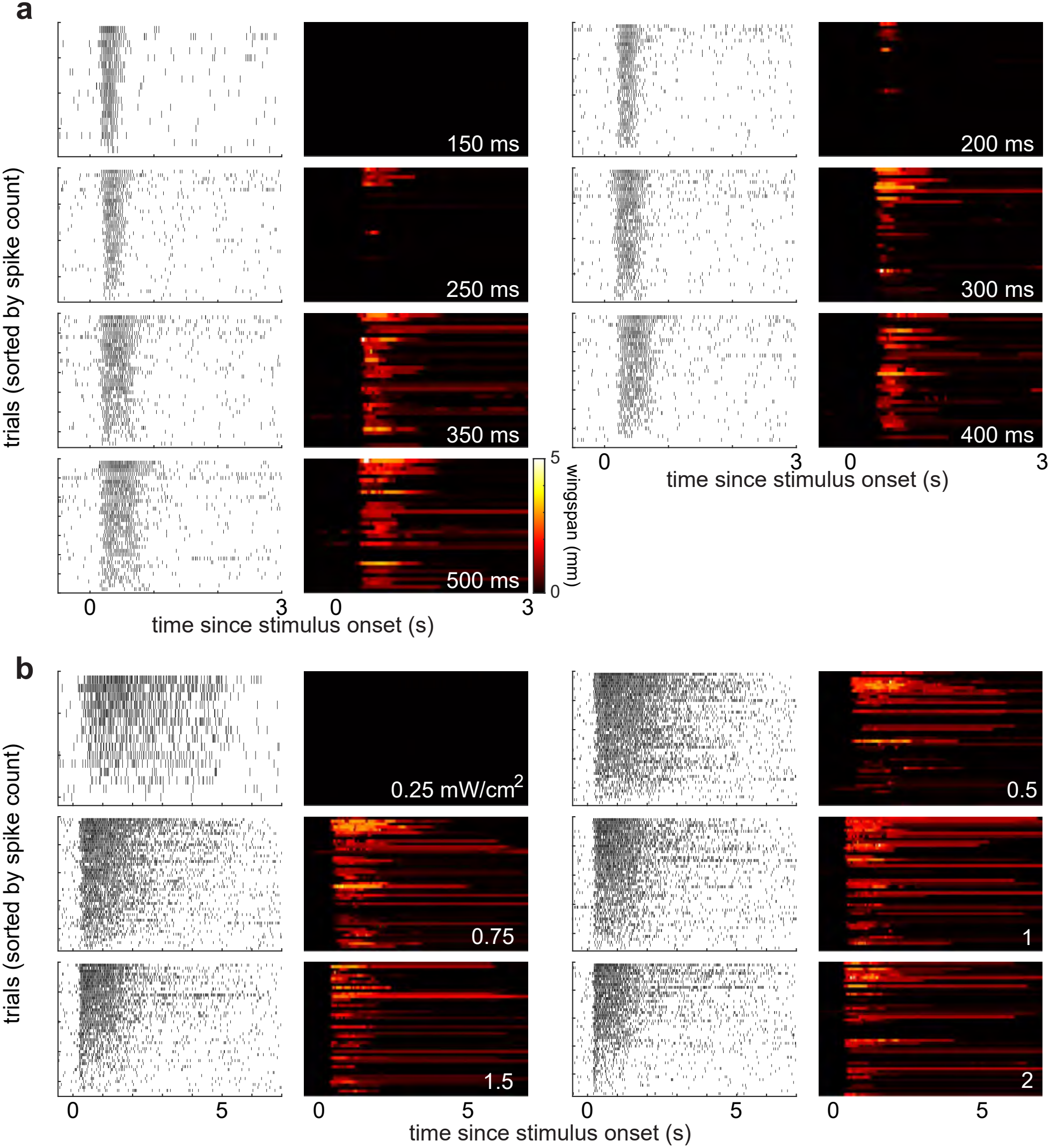
Trial-by-trial CL062 activity and wingspan change. **a.** Different stimulation durations at 1 mW/cm². **b.** 5 second stimulation using different light intensities. For both **a** and **b**, trials were sorted by the total number of action potentials within a 2 second period following stimulus onset. Left panels shows raster plot while right panel shows heatmap of wingspan change.

**Figure 2 Supplement 2.**
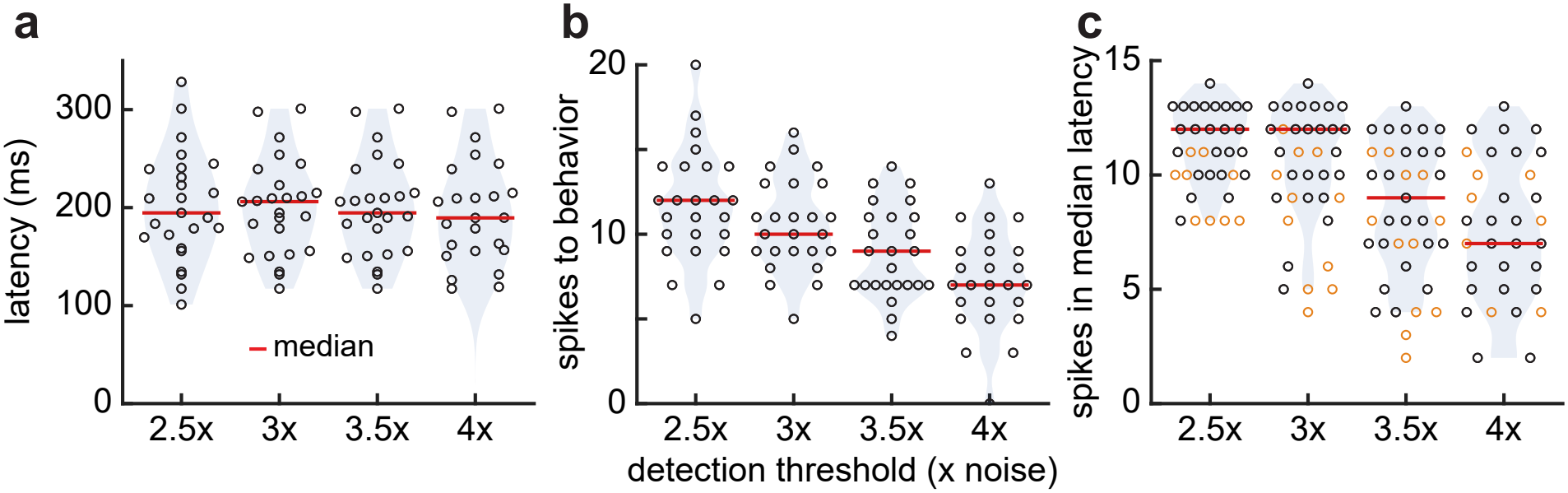
Sensitivity of latency and spike counts to action potential detection. **a.** Distribution of latency from first spike to behavior onset is consistent across detection thresholds. **b.** Distribution of spike counts from first spike to behavior onset is relatively consistent across detection thresholds. **c.** The number of spikes in the median latency period is consistent when the detection threshold is set at 2.5x and 3x the noise level (definition in Figure 1 S1). Trials with behavior are in black and trials without behavior are in orange.

**Figure 3 Supplement 1.**
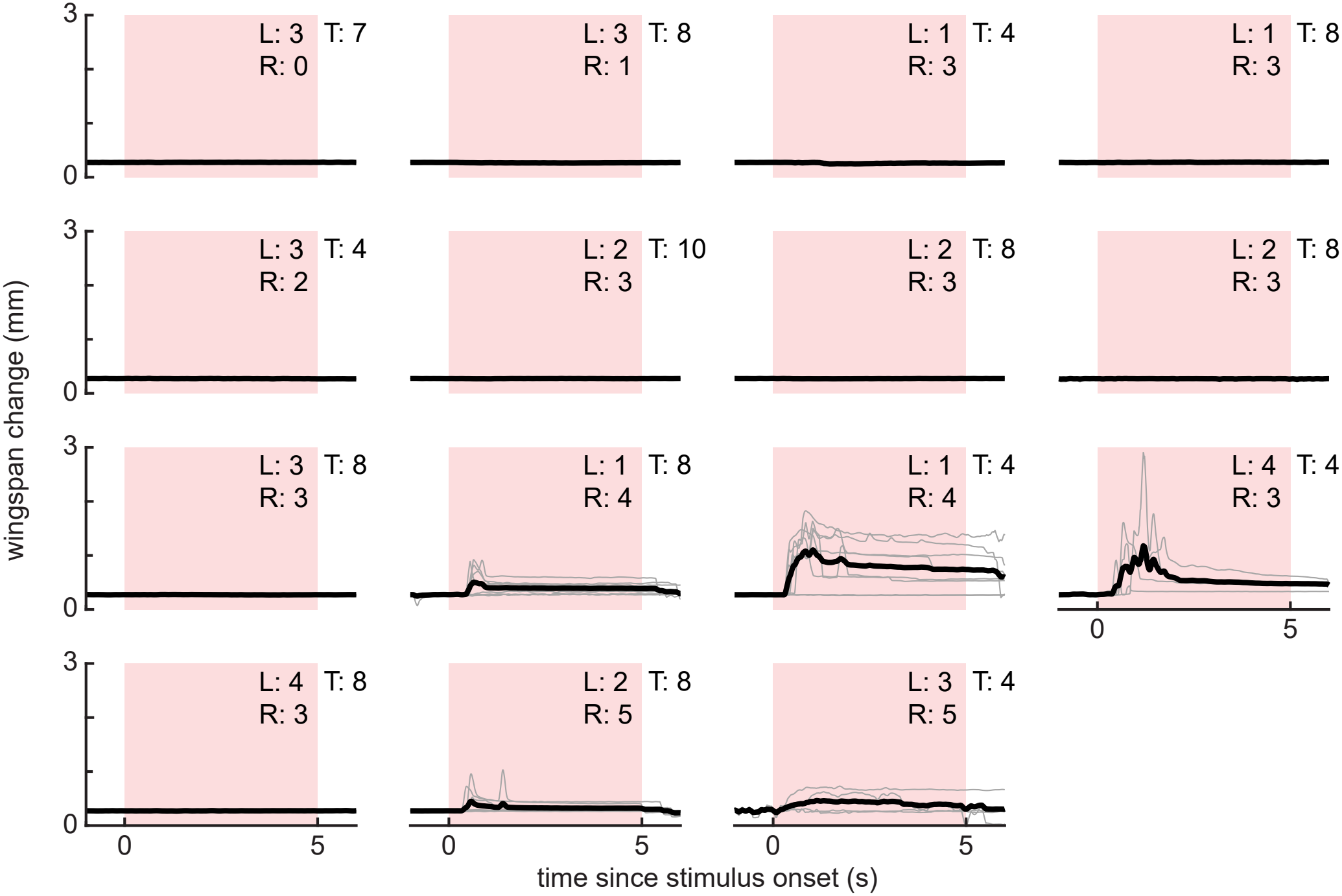
Wingspan responses for each fly with at least 3 neurons in a single hemisphere. Each gray trace is a single trial and the black is the average of the trials.

**Figure 4 Supplement 1.**
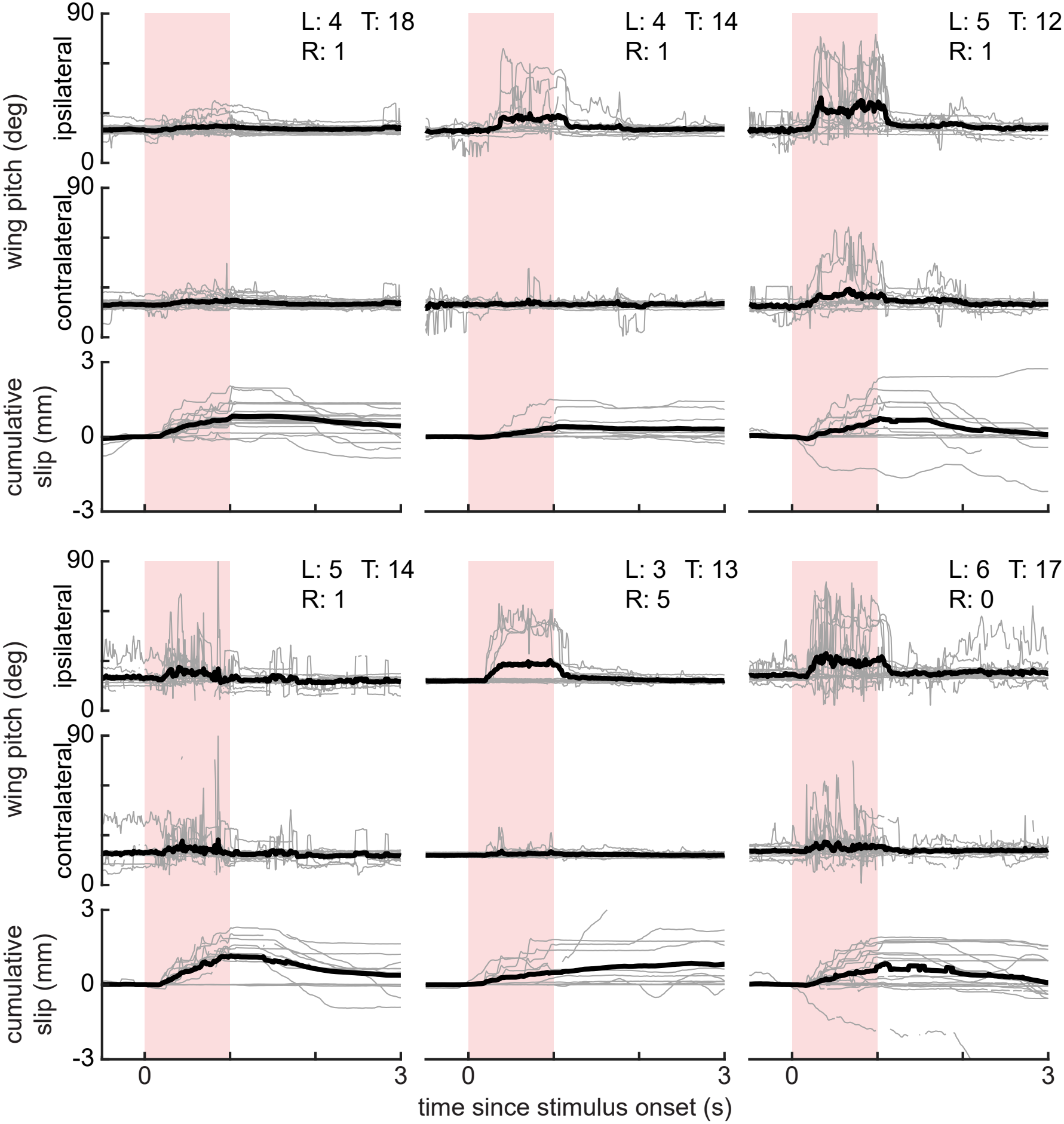
Wing pitch and cumulative slip for the six flies with at least 4 CL062 neurons labels within a single hemisphere. Ipsilateral and contralateral are relative to the hemisphere with more CL062 neurons labeled. Cumultive slip is also relative to the hemisphere with more CL062 neurons labeled (+toward,-away from). Each gray trace is a single trial and the black is the average of the trials.

**Figure 7-S1.**
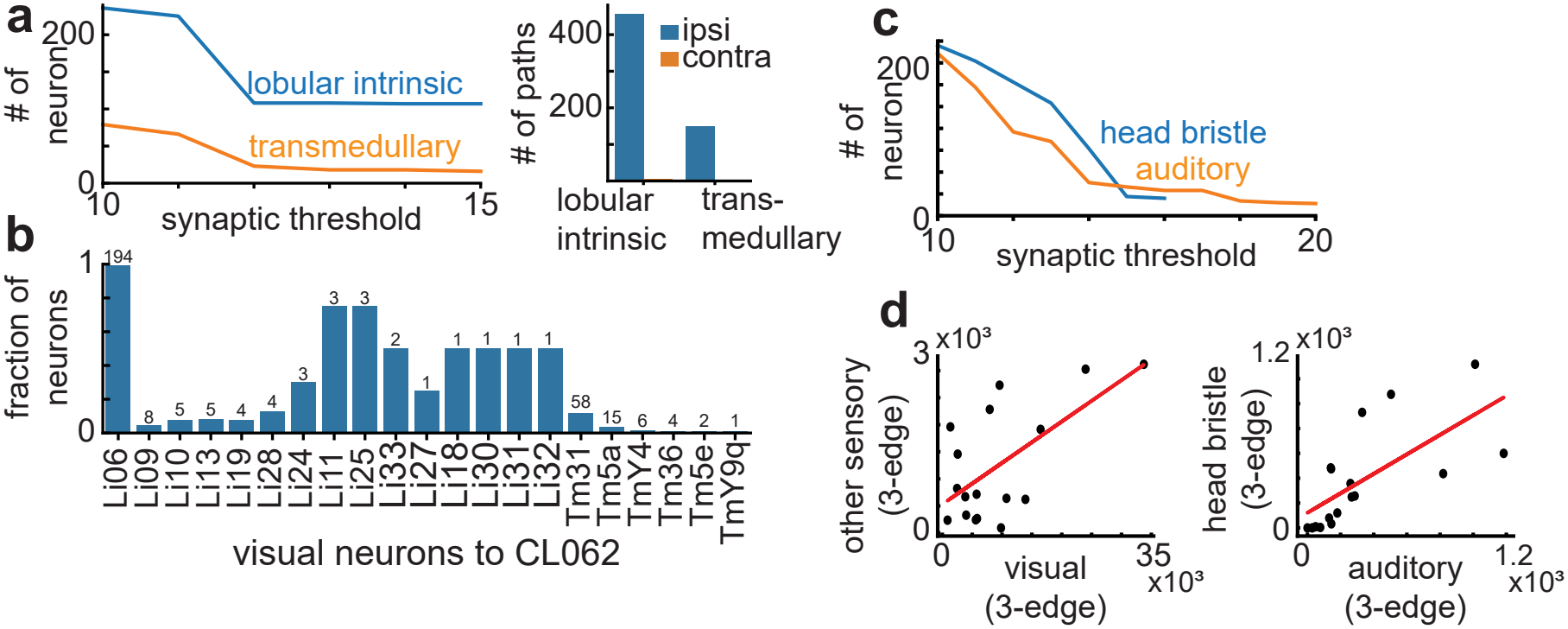
CL062 neurons receive predominantly ipsilateral sensory input with partial modular organization. a. Left: many optic lobe neurons reach ipsilateral CL062 neurons through 2-edge paths involving a single intermediate neuron. **Right:** number of ipsilateral and contralateral paths from optic lobe neurons to ipsilateral and contralateral CL062 neurons, computed at a threshold of ≥10 synapses per edge. **b.** Among optic lobe neuron types, nearly all Li06 neurons have predicted paths to CL062 neurons. Less numerous but larger neuron types, including Li24, Li11, Li25, and Li33, are also predicted to provide visual input to CL062. **c. Left:** head bristle and auditory sensory neurons reach CL062 neurons through 3-edge paths involving two intermediate neurons. **Right:** number of ipsilateral and contralateral paths from head bristle and auditory neurons to ipsilateral and contralateral CL062 neurons, using a ≥10 synapse threshold per edge. **d.** Total equivalent conductance (see Methods) from head bristle, auditory, and optic lobe neurons to individual CL062 neurons. A weak correlation is observed between the strength of inputs from different sensory modalities to the same CL062 neuron (Pearson’s correlation: left, r = 0.63, p = 0.0064; right, r = 0.68, p = 0.0025). Direct, 2-edge, and 3-edge paths were included in the analysis.

**Figure 8-S1.**
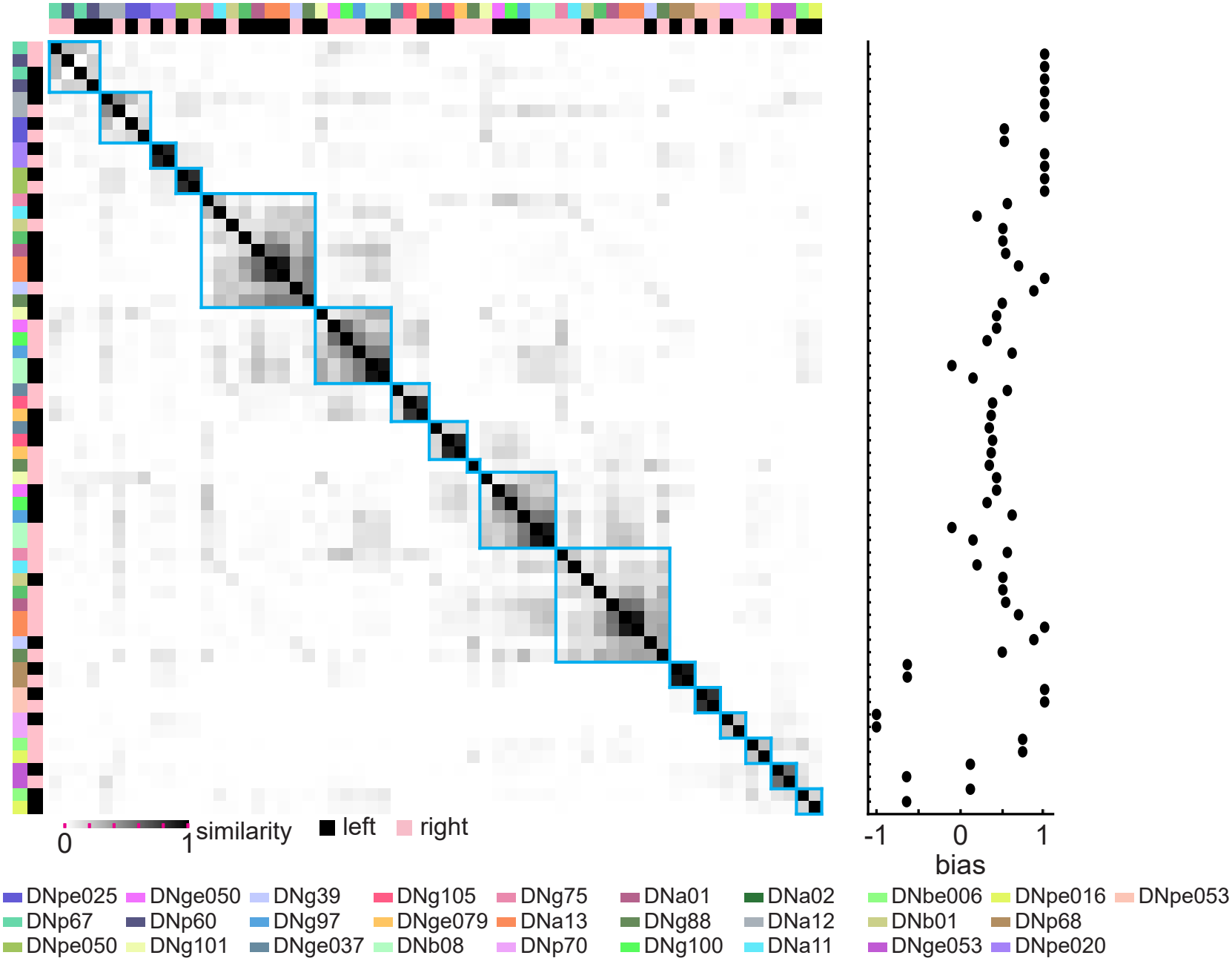
There is modularity in the postsynaptic connections across DNs downstream of CL062 and pC1d/e. DN clusters around a bias of zero do not form a large cluster as would be expected if the connections from shared DNs converged. DNs preferentially connected to CL062 (more negative bias) are dissimilar in their postsynaptic connections as compared to DNs preferentially connected to aIPg (more positive bias).

